# Stem-like Th17 cells generate pathogenic CD8αβ-like T cells that sustain chronic intestinal inflammation

**DOI:** 10.64898/2026.12.15.774190

**Authors:** G Beldi, V Razapova, A Gallerand, A Leblon, F Massa, H Ait-Oufella, C Harly, S Ivanov, L Peyrin-Biroulet, V Thevin, JC Marie, D Moulin, C Blin-Wakkach, A Wakkach

**Author notes:** To whom correspondence should be addressed to Abdelilah Wakkach, Faculté de médecine, 28 avenue de valombrose 06107 Nice cedex 2. Authors contributed equally to work (C Blin-Wakkach, A Wakkach).

## Abstract

**Background:** Th17 cells are implicated in inflammatory bowel disease, yet neutralisation of IL-17A or its receptor failed to improve Crohn’s disease and was associated with exacerbation. The effector state through which Th17 cells sustain intestinal inflammation remains poorly understood.

**Objective:** To determine how Th17 developmental plasticity contributes to intestinal inflammation and identify the mechanisms underlying their pathogenicity.

**Design:** Th17 cells were fate-mapped following transfer into Rag1^⁻/⁻^ recipients and during DSS colitis and profiled by single-cell RNA sequencing. Prospectively isolated stem-like and effector populations were transferred, and Zeb2 was disrupted by CRISPR–Cas9. Human intestinal CD4 T cell datasets from Crohn’s disease and ulcerative colitis were reanalysed.

**Results:** Fate-mapped Th17 cells gave rise to a CD4⁻CD8αβ⁺NKG2D⁺ population across spleen, mesenteric lymph nodes and colonic lamina propria, transcriptionally distinct from conventional CD8 T cells. Its frequency increased with disease progression and correlated with colitis severity, while in vivo CD8 depletion attenuated intestinal inflammation. Prospectively isolated SLAMF6⁺CXCR6⁻ stem-like cells, but not SLAMF6⁻CXCR6⁺ effectors, regenerated the effector compartment, generated CD8αβ⁺ progeny and transferred colitis. Disruption of Zeb2 in stem-like cells impaired CD8αβ⁺ generation and reduced colitogenic activity. Human intestinal CD4 T cell datasets revealed transcriptionally related stem-like, transitional and CD8-like states.

**Conclusion:** Stem-like Th17 cells sustain chronic intestinal inflammation by generating CD8αβ⁺ effector progeny through a Zeb2-dependent programme, extending Th17 plasticity beyond cytokine switching towards a remodelling of T-cell identity. These findings identify the developmental programme of pathogenic Th17 cells as a potential therapeutic target in IBD.

**CNRSUniversité:** *What is already known on this topic:*

- Th17 cells are developmentally plastic, and that plasticity has been understood as a conversion towards an IFN-γ-producing state; what these cells ultimately become was never established.

*What this study adds:*

- Th17 pathogenicity culminates in a change of lineage, not a change of cytokine: the cells that sustain disease have ceased to be CD4 T cells, and Zeb2 is required for them to get there.
- The same three states — stem-like, transitional and CD8-like — are discernible among intestinal CD4 T cells of patients with Crohn’s disease and ulcerative colitis.

*How this study might affect research, practice or policy:*

- The divergent outcomes of IL-17 and IL-23 blockade in Crohn’s disease fit this reading and imply that therapies aimed at effector products cannot produce lasting remission while the compartment that renews them persists.
- NKG2D, carried by this progeny and already an antibody target tested in Crohn’s disease, is a candidate for its selective removal.

## Introduction

Under homeostatic conditions, Th17 cells are predominantly localized at mucosal surfaces where they contribute to epithelial barrier integrity and host defense ^1–4^.

Although Th17 cells can adopt both homeostatic and pathogenic states, dysregulated Th17 responses have been implicated in the pathogenesis of inflammatory bowel disease (IBD) ^5–9^. However, the mechanisms by which Th17 cells promote chronic intestinal inflammation remain poorly understood.

Unexpectedly, therapeutic strategies targeting IL-17 have failed in patients with Crohn’s disease. Clinical blockade of IL-17A with Secukinumab not only failed to improve disease activity but was associated with disease exacerbation ^10,11^, whereas inhibition of IL-17Receptor with Brodalumab also resulted in worsening intestinal inflammation ^12,13^. In addition, several pharmacovigilance studies have reported de novo IBD following IL-17 blockade ^14,15^. Altogether, these observations indicate that the pathogenic contribution of Th17 cells to intestinal inflammation cannot be explained solely by IL-17 production.

Consistent with this concept, lineage-tracing studies have revealed that Th17 cells exhibit remarkable developmental plasticity and generate multiple effector populations during inflammation ^16–18^. Although much attention has focused on their conversion into IFN-γ-producing ex-Th17 cells ^19,20^, accumulating evidence indicates that IFN-γ itself is dispensable for the induction and maintenance of experimental colitis ^21,22^.These findings suggest that neither IL-17 nor IFN-γ alone explains the pathogenic potential of Th17 cells.

More recently, Th17 cells have been shown to contain a stem-like subset characterized by the expression of TCF1 and the activation of Wnt/β-catenin signaling ^23,24^. These cells exhibit long-term persistence, self-renewal capacity, and the ability to generate terminal effector progeny ^25^. Stem-like and long-lived properties are not restricted to murine Th17 cells, as human Th17 cells can display sustained proliferative capacity, persistence and developmental plasticity ^26^.

Collectively, these observations raise the possibility that the pathogenicity of Th17 cells is dictated not simply by cytokine production, but by a developmental program that sustains the generation of differentiated effector states. Here, by combining lineage tracing, single-cell transcriptomics, genetic perturbation and in vivo functional analyses, we uncover a differentiation hierarchy in which stem-like Th17 cells generate pathogenic CD8-like effectors through a Zeb2-dependent program. Extending these findings to human inflammatory bowel disease, analyses of independent intestinal CD4⁺ T-cell datasets from patients with Crohn’s disease and ulcerative colitis reveal Th17-associated CD8-like transcriptional programs alongside stem-like and transitional states, supporting a shared transcriptional organization across murine and human intestinal inflammation.

## RESULTS

### Th17 cells give rise to CD8αβ-like T cells during chronic intestinal inflammation

Whether Th17 cell plasticity is restricted to conventional CD4⁺ T-cell states or encompasses a broader repertoire of differentiation fates during chronic intestinal inflammation remains unknown. To address this question, we transferred purified in vitro-generated CD4⁺CD8⁻YFP⁺ Th17 cells from Il17a Cre, Rosa stop flox yfp mice (*IL17a*^Cre^*Rosa26*^YFP^) into Rag1⁻/⁻mice. Subsequently, recipient mice developed progressive colitis, characterized by marked weight loss and increased clinical disease scores, referred to as Th17 fate-mapping colitic mice (Supplementary Fig. 1A, B). Consistent with previous observations on Th17 plasticity ^17–19^, around 50% of YFP⁺ cells produced IFN-γ in lymphoid and intestinal tissues, with most IFN-γ-producing YFP positive cells no longer expressing IL-17 (Supplementary Fig. 1C, D). Unsupervised clustering analysis of single-cell RNA sequencing (scRNA-seq) on TCRαβ⁺YFP⁺ cells isolated from the mesenteric lymph nodes (MLNs) and spleens of Th17 fate-mapping colitic mice revealed 6 clusters in both organs (Fig. 1A-C). Based on their transcriptional signatures, these clusters were annotated. As expected, we observed that the YFP^+^ population was heterogeneous. It was composed of stem-like CD4 T cells (*Tcf7, Slamf6, Sell, Ly6c1, Ccr7*, *Bcl2*), CXCR6⁺ effector CD4 T cells (*Cxcr6*, *Ccr6*), exhausted-like CD4 T cells (*Pdcd1, Tox, Eomes, Gzmk*), proliferating CD4 T cells (*Mki67, Ccnb2, Hmgb2, Hmgn2*) and regulatory T cells (*Foxp3, Ctla4, Ikzf2 (helios)* and *Tnfrsf4(Icos)*). Interestingly, we observed a 6th cluster composed of CD8-like effector T cells characterized by expression of *Cd8a, Nkg7, Ccl5, S1pr5* and *Cx3cr1*, together with cytotoxic-associated genes including *Gzma, Gzmk* and *Klrk1* (Fig. 1C).

**Figure 1:**
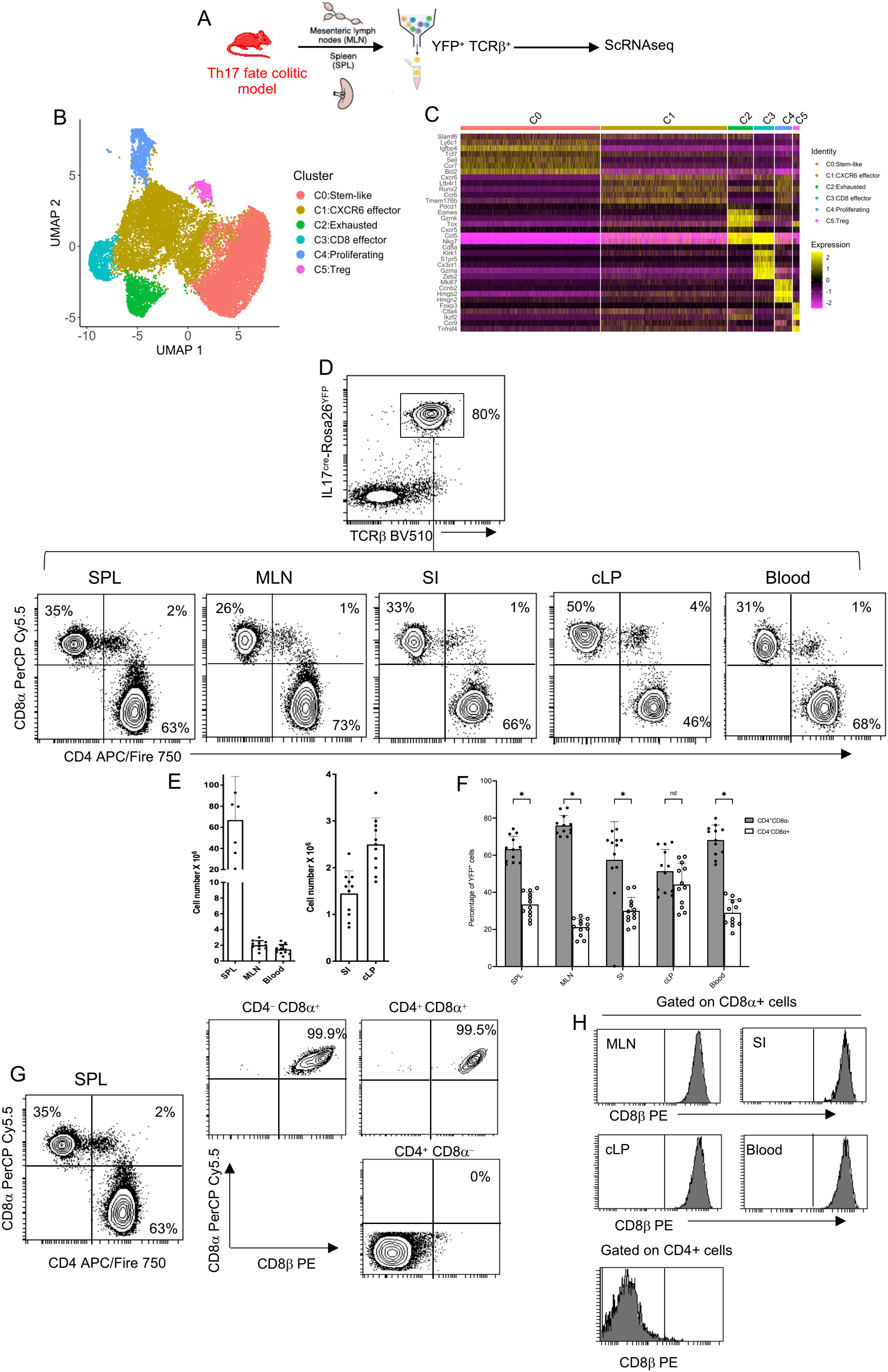
Th17 cells give rise to CD8αβ⁺ like T cells during chronic intestinal inflammation. **(A**) Experimental design for scRNA-seq analysis. (**B**) UMAP representation of unsupervised clustering of Th17-derived cells. (**C**) Heatmap showing the relative expression of genes differentially up-regulated in each cluster. (**D**) Representative flow cytometry analysis of CD4 and CD8α expression among TCRβ⁺YFP⁺ Th17 fate-mapped cells isolated from spleen (SPL), mesenteric lymph nodes (MLN), small intestine (SI), colonic lamina propria (cLP) and blood of Th17 fate-mapping colitic mice. Numbers indicate the frequencies of cells within the indicated gates. **(E**) Absolute numbers of Th17-derived CD4⁻CD8α⁺ cells in the indicated tissues. **(F**) Frequencies of CD4⁺CD8α⁻ and CD4⁻CD8α⁺ cells among TCRβ⁺YFP⁺ Th17 fate-mapped cells across the indicated tissues. Each symbol represents an individual mouse (n=12). (**G**) Representative flow cytometry analysis of CD8β expression by Th17-derived CD4⁻CD8α⁺ and CD4⁺CD8α⁺ cells compared with CD4⁺CD8α⁻ cells in the spleen. Numbers indicate the percentage of CD8β⁺ cells. **(H**) Representative histograms showing CD8β expression by Th17-derived CD8α⁺ cells isolated from MLN, SI, cLP and blood. CD8β expression in Th17-derived CD4⁺ cells is shown as a negative control. *p<0.05; ns= not significant.

The Th17 compartment was dominated by two major populations, stem-like and CXCR6⁺ which is associated with Th17, Th1 and regulatory T-cell programs, revealing substantial transcriptional plasticity within this compartment (Supplementary Fig. 2). Together, this first set of data revealed that a CD8αβ can derived from Th17 cells during chronic intestinal inflammation

### Th17 derived CD8αβ T cells composed a distinct effector T cells

To validate the CD8 population identified by scRNA-seq, we examined CD4 and CD8 expression among YFP⁺ T cells in which organs. Flow cytometry revealed three populations comprising CD4⁺CD8α⁻, CD4⁺CD8α⁺ and CD4⁻CD8α⁺ cells (Fig. 1D). CD4⁻CD8α⁺ cells were readily detected across lymphoid and intestinal tissues and in peripheral blood, accounting for a substantial fraction of the Th17-derived compartment (Fig. 1D–F). Virtually all CD8α-expressing Th17-derived cells co-expressed CD8β, whereas CD4⁺CD8α⁻ cells lacked CD8β expression (Fig. 1G, H), confirming that Th17-derived CD8-like cells acquire the conventional CD8αβ heterodimer in vivo.

We next examined the functional phenotype of Th17-derived CD8-like T cells. flow cytometry revealed that Th17-derived CD8-like T cells were predominantly activated (KLRG1⁺), particularly in the colonic lamina propria, whereas a smaller fraction expressed CD127 (Fig. 2A, B). Following PMA/ionomycin stimulation, CD8-like cells produced substantially more IFN-γ than their CD4⁺ counterparts across lymphoid and intestinal tissues, whereas TNF-α production was detected in both populations (Fig. 2C, D). In line with the *Klrk1 expression,* Th17-derived CD8-like T cells expressed NKG2D encoded by Klrk1 and this expression was largely restricted to the CD8 cells (Fig. 2E, F). Of transcriptional program analysis of Th17-derived CD8-like T cells and conventional CD8αβ T cells revealed that they were highly different (Supplementary Fig.3 A–C). Because the inflammatory phenotype of Th17-derived CD8-like T cells suggests that they could contribute to the chronic inflammation, we then tested this hypothesis by examining their relationship with disease severity. The frequency of CD8-like cells strongly correlated with colitis scores in the colon (R² = 0.93) and, to a lesser extent, in the small intestine (R² = 0.58) (Fig. 3A), linking their accumulation to intestinal pathology. We next assessed the functional contribution of the CD8 compartment during ongoing colitis using depleting antibodies against CD8α or CD8β. Both treatments resulted in profound depletion of CD8⁺ cells across lymphoid, intestinal and peripheral compartments (Fig. 3D), while preserving the CD4⁺ T-cell compartment (Fig. 3E). CD8 depletion markedly protected mice from disease, preventing weight loss and substantially reducing clinical colitis scores (Fig. 3B, C). Together, these findings establish that Th17 lineage cells can undergo an extensive phenotypic remodeling during chronic intestinal inflammation, to give rise to a distinct inflammatory CD8αβ effector T population.

**Figure 2:**
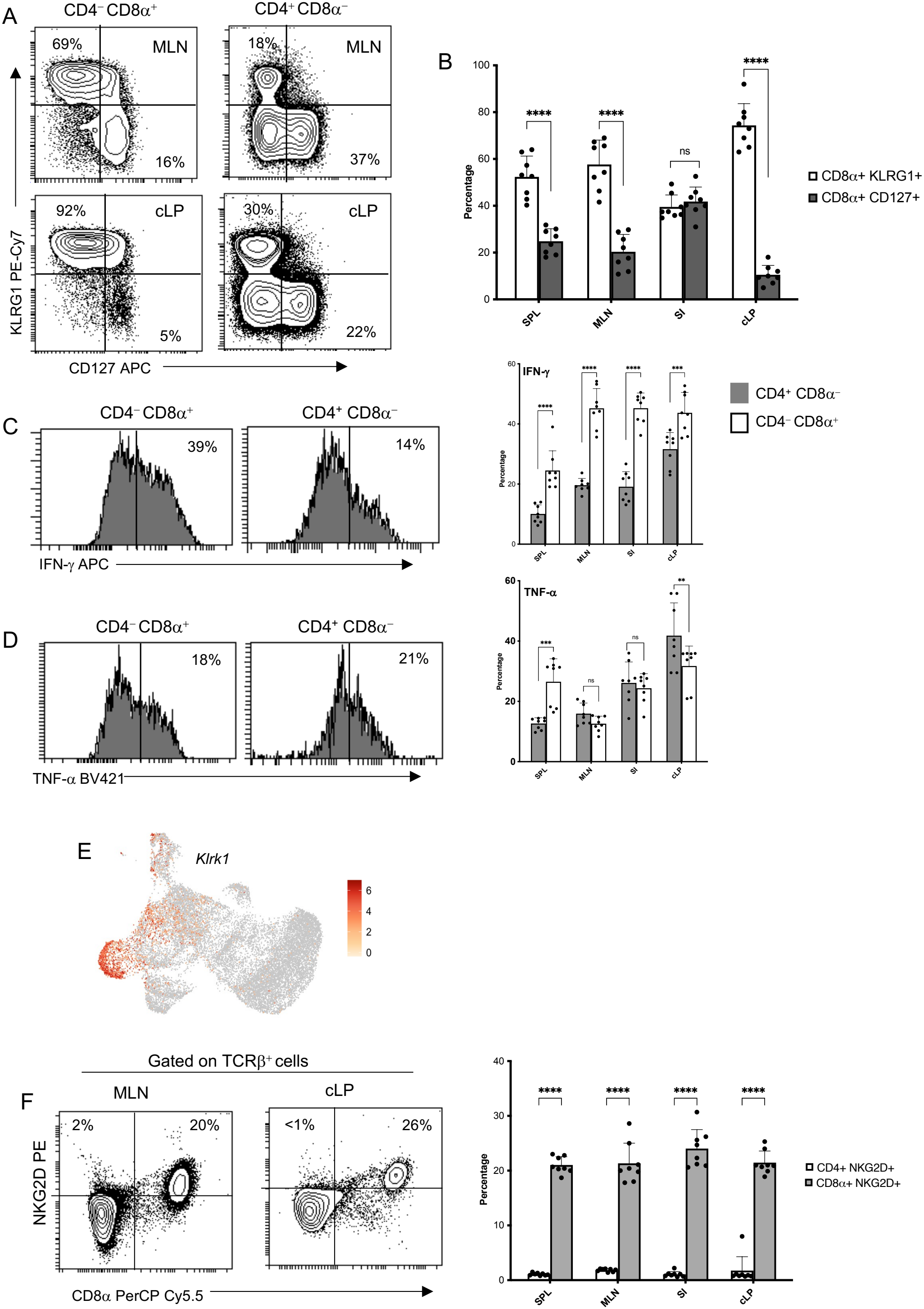
Th17-derived CD8-like cells display an effector phenotype. **(A**) Representative flow cytometry plots showing KLRG1 and CD127 expression by Th17-derived CD4⁻CD8α⁺ and CD4⁺CD8α⁻ cells isolated from MLN and cLP of Th17 fate-mapping colitic mice. (**B**) Frequencies of KLRG1⁺ and CD127⁺ cells among Th17-derived CD8-like cells in SPL, MLN, SI and cLP. (**C, D**) Representative histograms (left) and quantification (right) of IFN-γ (**C**) and TNFα (**D**) production by Th17-derived CD4⁻CD8α⁺ and CD4⁺CD8α⁻ cells in different tissues. (**E**) UMAP feature plot showing *Klrk1* expression across Th17-derived cells analyzed by scRNA-seq. (**F**) Representative flow cytometry plots showing NKG2D expression and quantification of NKG2D⁺ cells among CD4⁺ and CD8α⁺ T cells in SPL, MLN, SI and cLP (n=8). ns= not significant; **p<0.01; ***p<0.001; ****p<0.0001.

**Figure 3:**
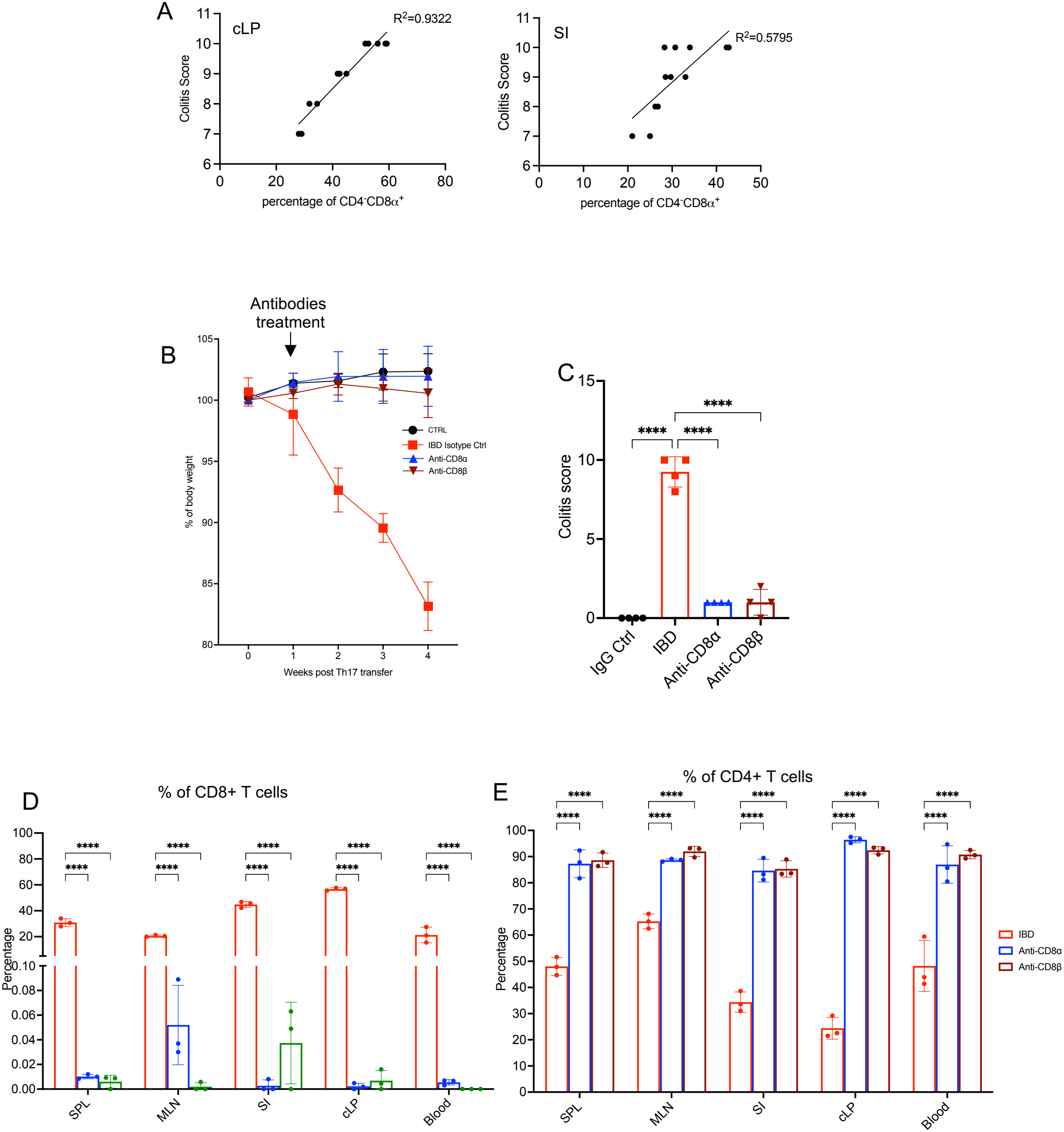
CD8-like cell accumulation is associated with colitis severity and CD8 depletion protects from disease. **(A**) Correlation between the frequency of Th17-derived CD4⁻CD8α⁺ cells in cLP (left) and SI (right) with colitis scores. Coefficients of determination (R²) are indicated. Body-weight changes (**B**) and colitis scores (**C**) in mice with established Th17-transfer colitis treated with isotype control, anti-CD8α or anti-CD8β antibodies. (**D**) Frequencies of CD8⁺ T cells in the indicated tissues following treatment with isotype control, anti-CD8α or anti-CD8β antibodies. **(E**) Frequencies of CD4⁺ T cells in the indicated tissues following anti-CD8α or anti-CD8β treatment. Each symbol represents an individual mouse (n=4). \*\*\*\**p*<0.0001.

### Th17 derived CD8 T cells arise from stem-like Th17 cells

We next investigated the origin of the Th17-derived CD8-like T cells. First, we performed transcriptional entropy and pseudotime analyses using DPT and Palantir. Both approaches consistently positioned the stem like cluster at the earliest and most plastic state of the inferred differentiation continuum, predicting a precursor relationship between stem-like and downstream Th17 states (Supplementary Fig. 4A, B). We therefore used SLAMF6 and CXCR6 to prospectively distinguish stem-like and effector Th17 populations (Fig. 4A). SLAMF6⁺CXCR6⁻ cells were predominantly CD4⁺ and enriched in secondary lymphoid organs and peripheral blood, whereas SLAMF6⁻CXCR6⁺ cells were enriched for Th17-derived CD8-like T cells and accumulated in the inflamed small intestine and colon (Fig. 4B, C). This observation suggests that stem-like (SLAMF6⁺CXCR6⁻) could give rise to the Th17-derived CD8-like T cells. To this end, sorted SLAMF6⁺CXCR6⁻ or SLAMF6⁻CXCR6⁺ CD4 T cells from spleen of Th17 fate-mapping colitic mice were transferred into Rag1⁻/⁻ recipients and the presence of CD8 T cells analyzed as described in Fig. 4D. Five weeks after transfer, SLAMF6⁺CXCR6⁻ cells efficiently regenerated the CXCR6⁺ effector compartment, whereas 97% of transferred CXCR6⁺ cells remained CXCR6⁺ cells (Fig. 4E). Importantly, only recipients of SLAMF6⁺CXCR6⁻ cells developed substantial weight loss and severe colitis (Fig. 4F, G) suggesting that CD8-like derived from stem-like (SLAMF6⁺CXCR6⁻) cells contribute actively to the pathology. Critically, SLAMF6⁺CXCR6⁻ cells generated CD8-like progeny across lymphoid and intestinal tissues, whereas CXCR6⁺ effectors did so at a frequency 18-fold lower (37% versus 2% respectively) (Fig. 4H).

**Figure 4:**
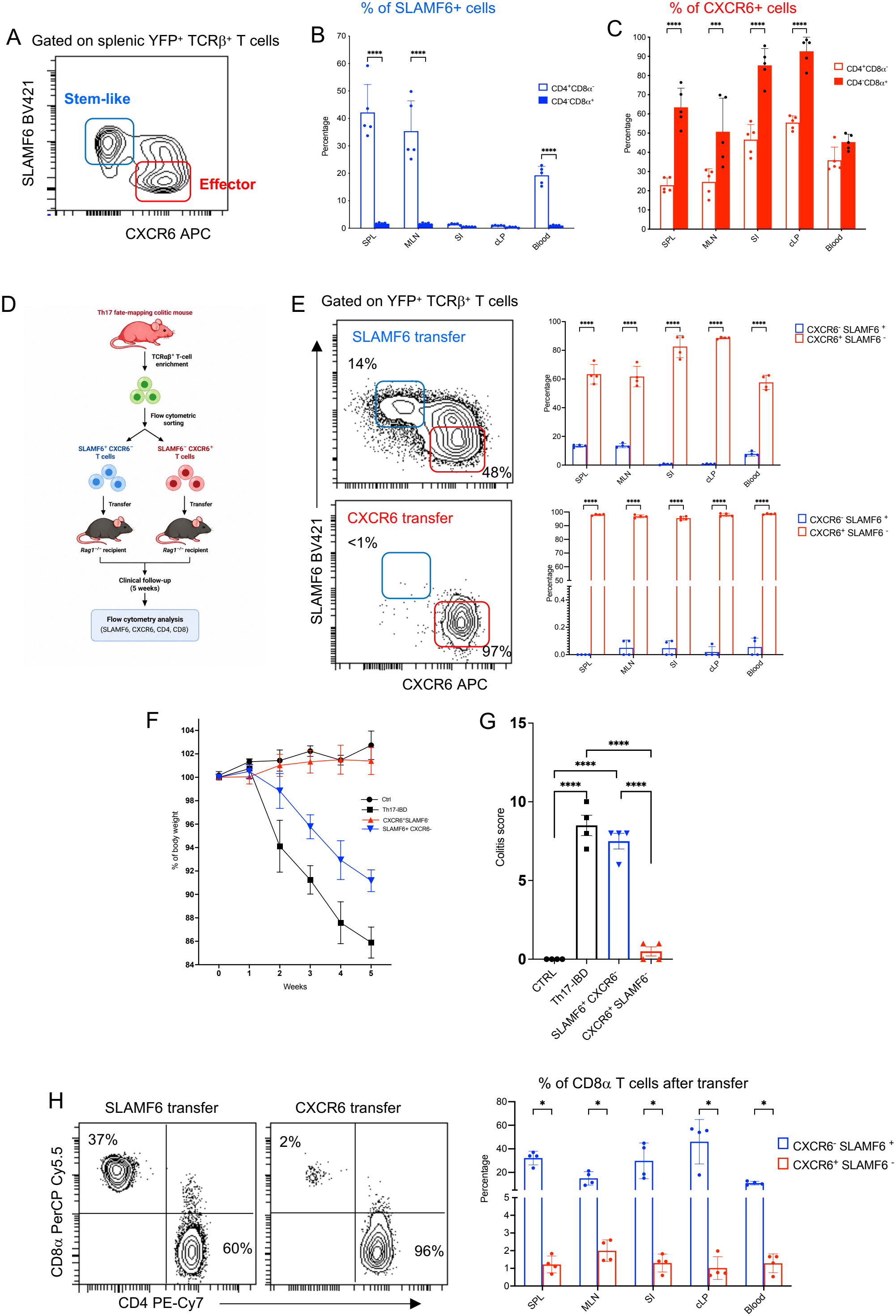
Stem-like Th17 cells constitute a pathogenic reservoir that generates CD8-like effector cells. **(A**) Representative flow cytometry plot showing the identification of SLAMF6⁺CXCR6⁻ stem-like and SLAMF6⁻CXCR6⁺ effector populations among splenic YFP⁺TCRβ⁺ Th17 fate-mapped cells from Th17 fate-mapping colitic mice. Frequencies of CD4⁺CD8α⁻ and CD4⁻CD8α⁺ cells within the SLAMF6⁺CXCR6⁻ (**B**) and SLAMF6⁻CXCR6⁺ (**C**) compartments in SPL, MLN, SI, cLP and blood. **(D**) Schematic representation of adoptive transfer strategy. (**E**) Representative flow cytometry plots (left) and quantification (right) of SLAMF6⁺CXCR6⁻ and SLAMF6⁻CXCR6⁺ donor-derived cells recovered from the indicated tissues, 5 weeks after adoptive transfer of sorted SLAMF6⁺CXCR6⁻ stem-like cells (top) or SLAMF6⁻CXCR6⁺ effector cells (bottom) into Rag1⁻/⁻ recipients. Body-weight changes (**F**) and colitis scores (**G**) following adoptive transfer of SLAMF6⁺CXCR6⁻ stem-like or SLAMF6⁻CXCR6⁺ effector cells into Rag1⁻/⁻ recipients. Control and unfractionated Th17-transferred mice are shown for comparison. **(H**) Representative flow cytometry plots (left) and quantification (right) of CD4⁻CD8α⁺ CD8-like cells recovered from the indicated tissues after transfer of SLAMF6⁺CXCR6⁻ stem-like or SLAMF6⁻CXCR6⁺ effector cells. \**p*<0.05; \*\*\**p*<0.001; \*\*\*\**p*<0.0001; ns= not significant.

To independently validate this precursor–progeny relationship, we used an orthogonal TCF1-YFP reporter strategy. Consistent with the SLAMF6/CXCR6 transfer experiments, only TCF1-YFP^high^SLAMF6⁺ stem-like cells regenerated the CD8-like compartment and induced colitis, whereas TCF1-YFP⁻CXCR6⁺ effectors failed to do so (Supplementary Fig. 5).

To determine whether the emergence of Th17-derived CD8-like T cells extends beyond the lymphopenic transfer setting, we examined their differentiation during DSS-induced colitis in immunocompetent IL-17 fate-mapping mice (Fig. 5A-C). Th17-derived CD8-like cells emerged following DSS treatment (Fig 5C), concomitant with remodeling of the Th17 compartment from a SLAMF6⁺ stem-like toward a CXCR6⁺ effector phenotype (Fig 5B). Thus, the generation of Th17-derived CD8-like cells is not restricted to lymphopenic hosts but also occurs during intestinal inflammation in immunocompetent mice. Together, these complementary approaches identify stem-like Th17 cells as a reservoir of developmental and colitogenic potential that gives rise to pathogenic CD8-like progeny during intestinal inflammation.

**Figure 5:**
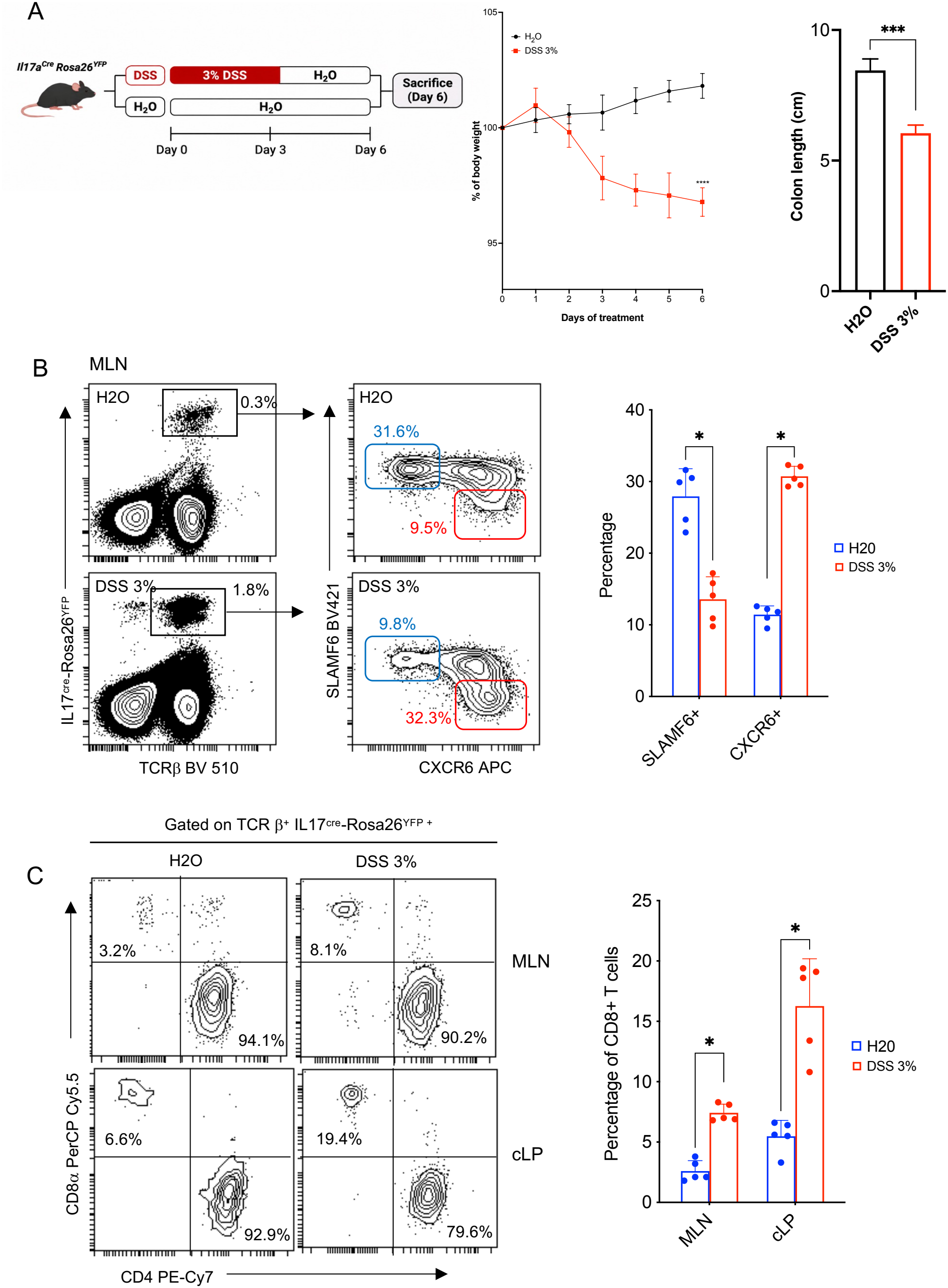
Intestinal inflammation promotes a stem-like-to-effector Th17 transition associated with the emergence of CD8-like cells in immunocompetent mice. **(A**) Daily recording of body weight during administration of 3% DSS or water (H₂O) to IL-17 fate-mapping reporter mice (left) and colon length at the end of treatment (right). **(B**) Representative flow cytometry plots showing YFP⁺ IL-17 lineage-traced cells and SLAMF6 and CXCR6 expression within this population in the MLN of control and DSS-treated mice (left). Quantification of SLAMF6⁺ and CXCR6⁺ cells among YFP⁺ IL-17 lineage-traced cells is shown on the right. **(C**) Representative flow cytometry plots showing CD4 and CD8α expression among TCRβ⁺YFP⁺ IL-17 lineage-traced cells from the MLN and cLP of control and DSS-treated mice (left), and quantification of CD4⁻CD8α⁺ CD8-like cells in the indicated tissues (right). Each symbol represents an individual mouse (n=5). *p<0.05; \*\*\**p*<0.001.

### Zeb2 licenses the differentiation of stem-like Th17 cells into pathogenic CD8-like T cells

We next sought to define the transcriptional mechanism underlying the transition from stem-like Th17 cells to pathogenic CD8-like progeny. Among transcription factors associated with the CD8-like state, *Zeb2* emerged as a prominent candidate, with strong expression in the CD8-like cluster but minimal expression in stem-like Th17 cells (Fig 6A). To determine whether Zeb2 functionally controls this fate transition, we disrupted *Zeb2* by CRISPR–Cas9 in sorted SLAMF6⁺ stem-like Th17 cells, from spleen of Th17 fate-mapping colitic mice, before transfer into Rag1⁻/⁻ recipients, Sanger sequencing and ICE analysis confirmed efficient editing of the *Zeb2* locus (83% indels; Supplementary Fig 6) compared to negative control sgRNA (Supplementary Fig 6 bis)

**Figure 6:**
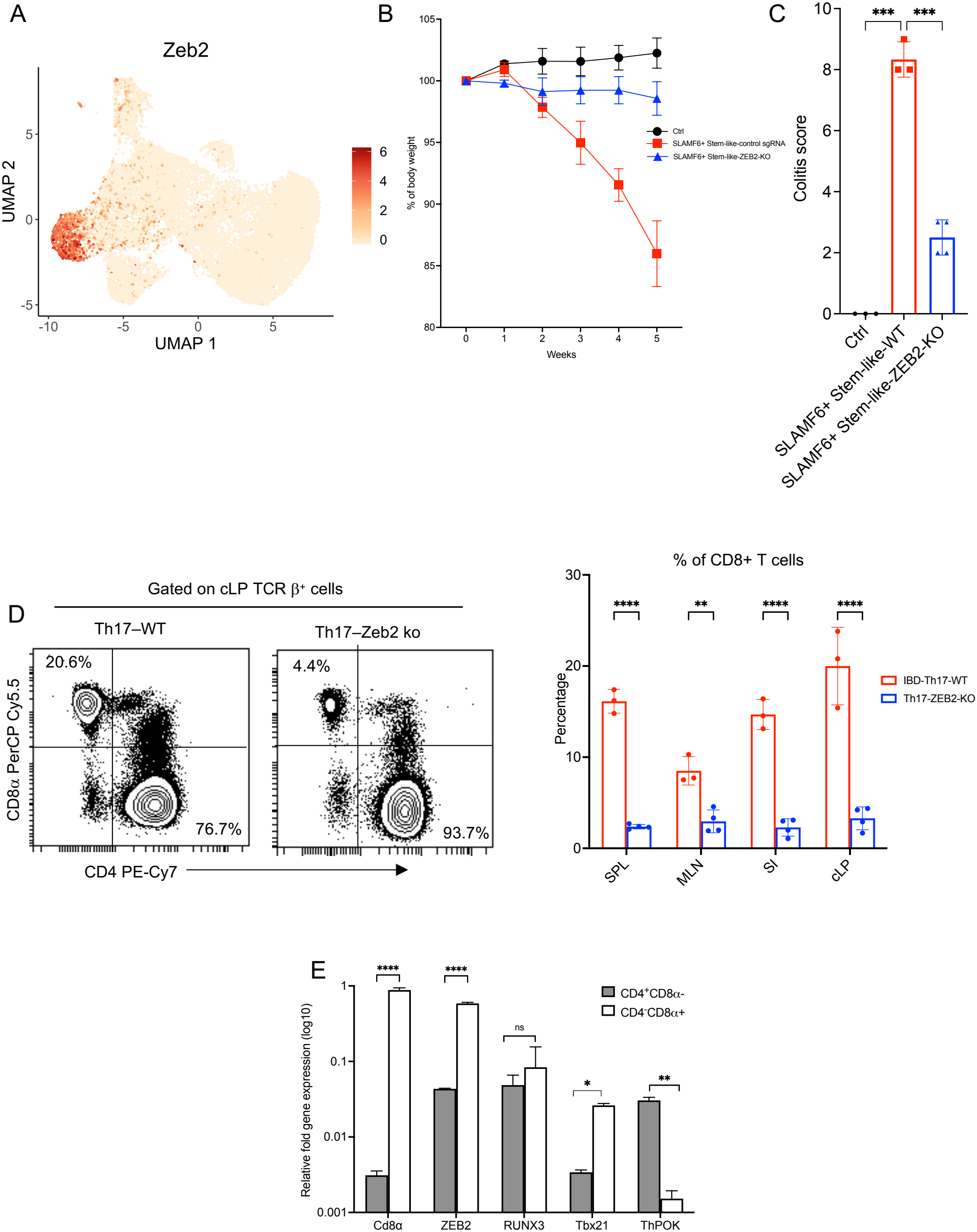
Zeb2 is required for Th17-derived CD8-like differentiation and chronic intestinal inflammation. **(A**) UMAP feature plot showing *Zeb2* expression across Th17-derived cells analyzed by scRNA-seq. Body-weight changes (**B**) and colitis scores (**C**) following adoptive transfer of control sgRNA or Zeb2-deficient SLAMF6⁺ stem-like Th17 cells into Rag1⁻/⁻ recipients. (**D)** Representative flow cytometry plots showing CD4 and CD8α expression among TCRβ⁺ cells recovered from the cLP of recipients (left), and quantification of CD4⁻CD8α⁺ CD8-like cells in the indicated tissues (right). (**E**) Relative expression of *Cd8a*, *Zeb2*, *Runx3*, *Tbx21* and *Thpok* in sorted Th17-derived CD4⁺CD8⁻ and CD4⁻CD8⁺ cells, determined by quantitative PCR. ns= not significant; \**p*<0.05; \*\**p*<0.01; \*\*\**p*<0.001; \*\*\*\**p*<0.0001.

Zeb2 loss profoundly impaired the generation of Th17-derived CD8-like cells across lymphoid and intestinal tissues and markedly reduced colitogenic activity (Fig. 6B–D). Thus, Zeb2 is required for the conversion of stem-like Th17 cells into pathogenic CD8-like progeny during chronic intestinal inflammation.

Consistent with this functional requirement for Zeb2, sorted Th17-derived CD4⁻CD8⁺ cells showed increased *Zeb2*, *Cd8a* and *Tbx21* expression compared with CD4⁺CD8⁻ cells, together with pronounced downregulation of *Thpok*, whereas *Runx3* expression remained unchanged (Fig. 6E). Thus, acquisition of the CD8-like fate represents a distinct transcriptional reprogramming of the Th17 lineage.

### Human intestinal CD4⁺ T cells display the Th17-derived CD8-like transcriptional program and stem-like-to-effector organization

Finally, we investigated whether the Th17 plasticity and differentiation programs identified in mice are reflected in IBD. We first reanalyzed published single-cell RNA-sequencing datasets of intestinal CD4⁺ T cells isolated from the inflamed mucosa of patients with Crohn’s disease ^27^ (Fig 7A). Integrated analysis of RNA and surface protein expression across WNN clusters revealed heterogeneous distributions of stem-like, Th17, regulatory, transitional and cytotoxic signatures, highlighting the coexistence of distinct but partially overlapping differentiation programs (Fig. 7B). Projection of the murine Th17-derived CD8-like transcriptional signature onto a CITE-seq atlas identified two discrete CD4⁺ T-cell populations (clusters 16 and 21) enriched for this program (Fig. 7C–D). These populations exhibited prominent cytotoxic and effector-associated transcriptional features and predominantly mapped to the TEMRA compartment following independent integration (Supplementary Fig. 7A-B).

**Figure 7:**
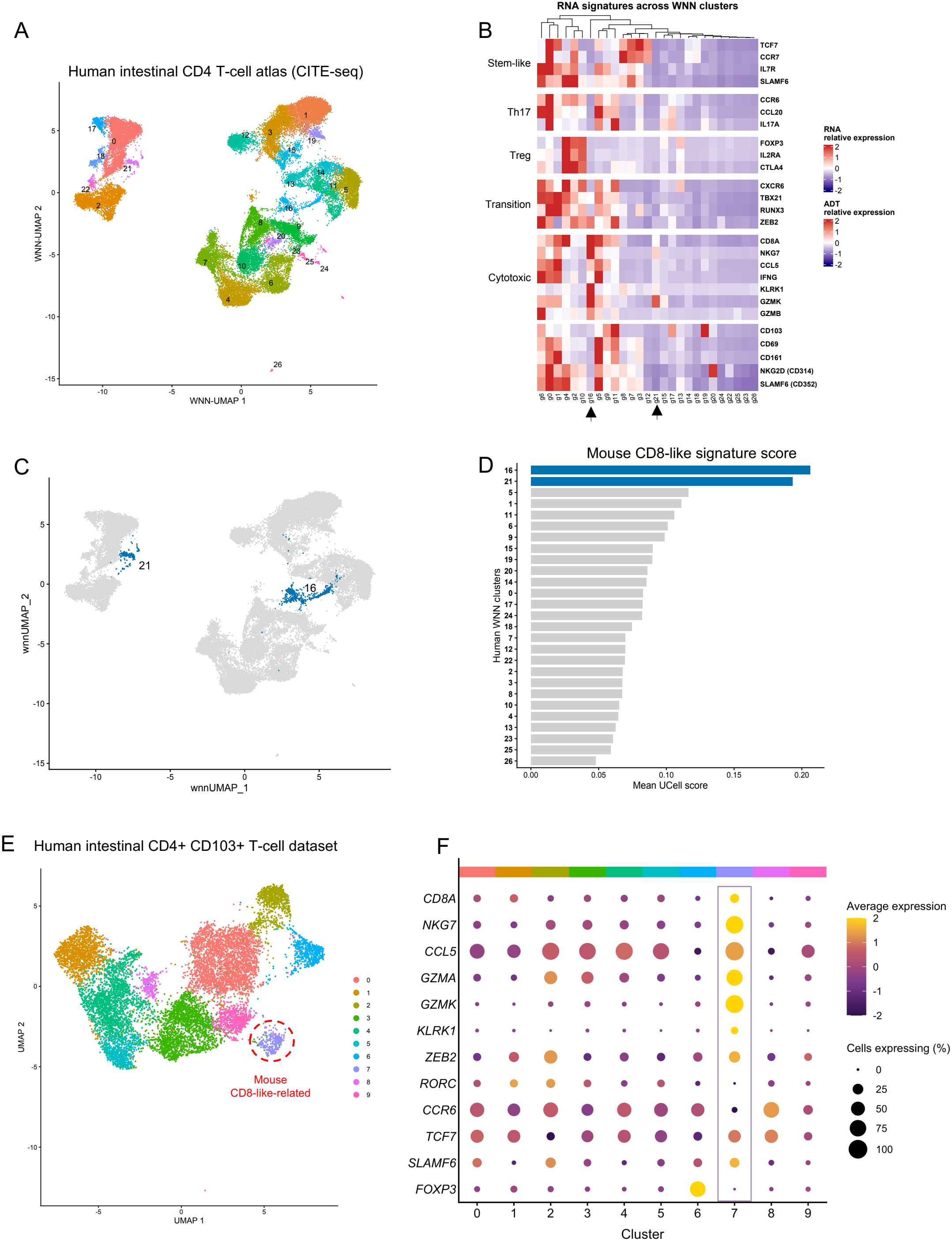
Human intestinal CD4 T cells harbor a transcriptional state related to the murine Th17-derived CD8-like program. **(A**) WNN-UMAP representation of the human intestinal CD4 T-cell CITE-seq dataset, showing the transcriptionally defined cell clusters. **(B**) Heatmap showing relative expression of selected RNA signatures associated with stem-like, Th17, Treg, transition and cytotoxic states across WNN-defined clusters. Selected ADT markers are shown at the bottom. Arrows indicate clusters 16 and 21. **(C**) WNN-UMAP highlighting cells belonging to clusters 16 and 21, identified as populations displaying transcriptional features related to the murine Th17-derived CD8-like state. **(D**) Mean module scores for the murine CD8-like transcriptional signature across human WNN-defined clusters. Clusters 16 and 21, highlighted in blue, show the highest enrichment for the murine CD8-like signature. **(E**) UMAP representation of an independent human intestinal CD4⁺CD103⁺ T-cell dataset. The population transcriptionally related to the murine CD8-like state is indicated by the red dashed circle. **(F**) Dot plot showing the expression of selected genes associated with distinct transcriptional states across human intestinal CD4⁺CD103⁺ T-cell clusters. Dot size indicates the percentage of expressing cells, and color represents scaled average expression. Cluster 7, highlighted by a purple outline, is enriched for the cytotoxic/CD8-like transcriptional program.

We next examined an independent dataset of intestinal CD4⁺CD103⁺ tissue-resident T cells ^27^. This analysis identified a distinct population (cluster 7) exhibiting a transcriptional program resembling the murine Th17-derived CD8-like state, characterized by expression of *CD8A, NKG7, CCL5, ZEB2, KLRK1, GZMA* and *GZMK* (Fig. 7E-F).

To further investigate the relationship between these states, we analyzed an independent single-cell transcriptomic dataset of intestinal CD4⁺ T cells from patients with ulcerative colitis ^28^. This dataset comprised six transcriptionally defined populations, including Stem-like, TINT, Th17, ITGA1, TCM and TREG subsets (Fig. 8A). Mapping of a CD8-like transcriptional signature comprising *CD8A, NKG7, CCL5* and *GZMA* revealed its preferential enrichment within the Th17 subset, with an additional fraction of ITGA1 T cells (Fig. 8B–D). Consistently, the Th17 cells express *RORC, CCR6* and *CXCR6*, whereas the Stem-like population was characterized by *Tcf7* and *Slamf6* expression. In contrast, the TREG population exhibited preferential *FOXP3* expression (Fig. 8C). To explore the transcriptional relationships among these clusters, we next performed trajectory inference using Slingshot. Pseudotime analysis revealed an ordered distribution of cell states, with Stem-like cells predominantly occupying early pseudotime positions and Th17 cells enriched at later stages, while TINT and ITGA1 populations displayed intermediate distributions (Fig. 8E). Projection of the inferred trajectory onto the UMAP highlighted a continuum extending from the Stem-like compartment through TINT cells toward the Th17 population (Fig. 8F, G). Notably, the emergence of the CD8-like transcriptional program was associated with later pseudotime positions, suggesting that acquisition of cytotoxic features accompanies the progression toward a differentiated Th17-associated state.

**Figure 8:**
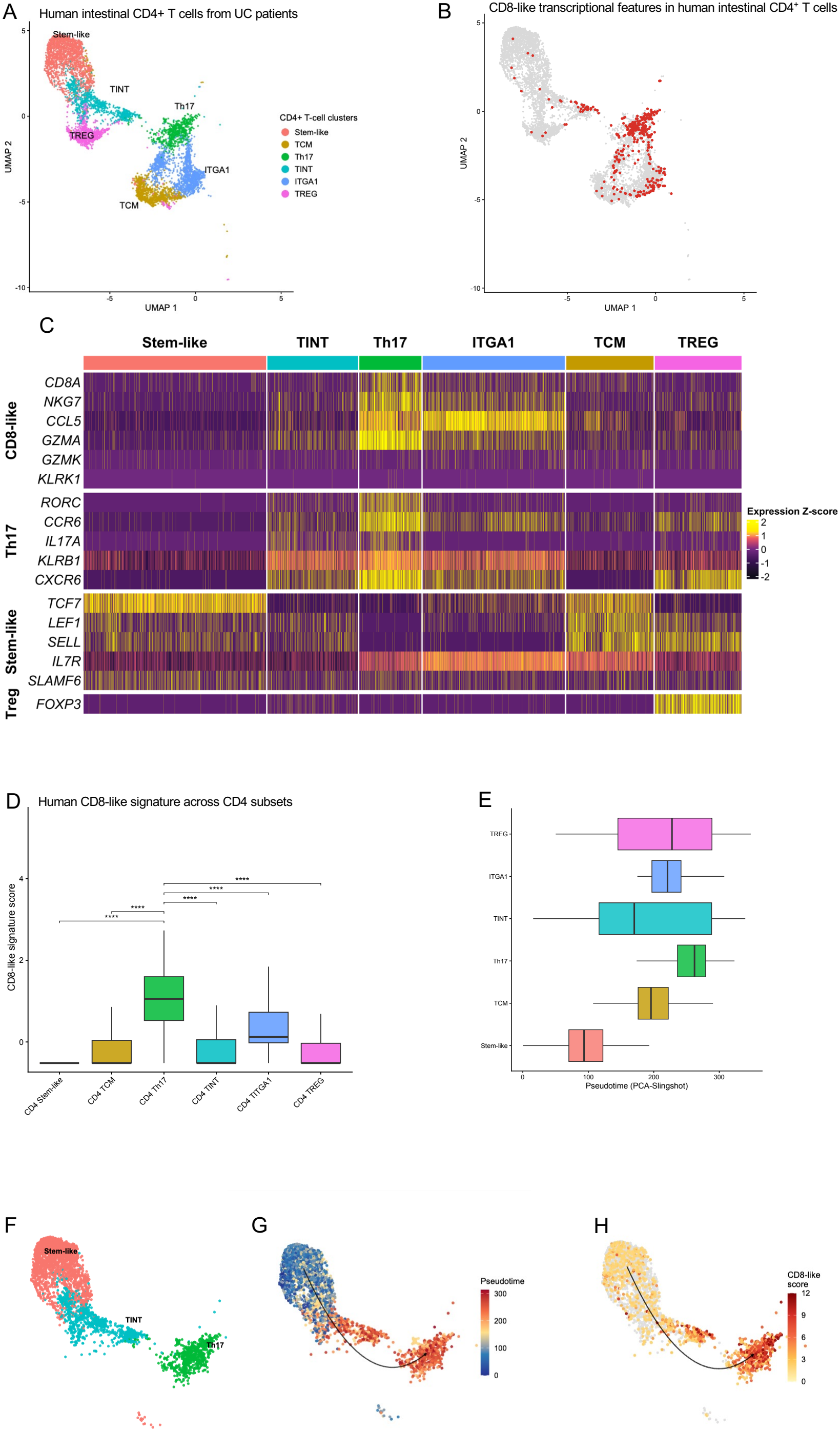
Human intestinal Th17 cells exhibit a CD8-like transcriptional program associated with a stem-like-to-effector trajectory in ulcerative colitis (UC). **(A)** UMAP representation of intestinal CD4⁺ T cells from patients with UC, using the single-cell RNA-sequencing dataset ^28^. **(B)** UMAP highlighting cells expressing a human CD8-like transcriptional signature, predominantly distributed within the Th17 cluster and, to a lesser extent, the ITGA1 cluster. **(C)** Heatmap showing the expression of selected genes associated with CD8-like, Th17, stem-like and regulatory T-cell programs across the six intestinal CD4⁺ T-cell populations. Columns represent individual cells grouped by transcriptional population, and rows represent genes. Colors indicate scaled gene expression (Z-scores). **(D)** Distribution of the CD8-like transcriptional signature score across the six CD4⁺ T-cell populations, showing preferential enrichment in Th17 cells. Box plots indicate the median and interquartile range, with whiskers representing the distribution according to the plotting method. Statistical significance is indicated above the plots. **(E)** Distribution of pseudotime values across the six transcriptional populations following trajectory inference using Slingshot, showing earlier pseudotime positions for Stem-like cells and later positions for Th17 cells, with TINT cells occupying intermediate positions. **(F)** UMAP representation of Stem-like, TINT and Th17 populations selected for trajectory analysis **(G)** Projection of Slingshot-inferred pseudotime onto the UMAP, with the inferred trajectory overlaid. Colors represent increasing pseudotime from early Stem-like states toward differentiated Th17 states. **(H)** Projection of the CD8-like transcriptional signature score onto the same UMAP and inferred trajectory, showing enrichment of the CD8-like program toward later pseudotime positions associated with Th17 cells.

Together, these analyses across independent human intestinal CD4⁺ T-cell datasets identify stem-like, transitional and CD8-like effector-associated states that parallel key features of the Th17 differentiation program established experimentally in mice. Although the human transcriptomic data do not directly establish lineage relationships, they support the relevance of a conserved Th17-associated cellular organization in intestinal inflammation.

## DISCUSSION

Th17 cells display substantial functional plasticity, yet how this plasticity is organized and sustained during chronic intestinal inflammation remains incompletely understood. Here, we identify a differentiation hierarchy in which stem-like Th17 cells constitute a reservoir of developmental potential capable of generating a distinct CD8-like effector population during intestinal inflammation. These cells emerge progressively with disease, acquire transcriptional and phenotypic features normally associated with CD8 T cell differentiation, and are linked to colitis severity. Mechanistically, we identify Zeb2 as a critical regulator of this transition. Importantly, reanalysis of independent human intestinal CD4+ T cell datasets from patients with Crohn’s disease and ulcerative colitis revealed transcriptionally related CD8-like states within the CD4 compartment, supporting the potential relevance of this differentiation program to the human intestine. Together, these findings suggest that Th17 pathogenicity is encoded not solely by the cytokines these cells produce, but by their position within a dynamically maintained differentiation hierarchy.

The existence of a stem-like Th17 compartment provides a framework for understanding how Th17 responses are maintained during chronic intestinal inflammation and highlights the importance of developmental capacity rather than effector function alone in determining pathogenicity. In IFN-γ reporter mice, IFN-γ-negative progenitor-like CD4 T cells efficiently transferred colitis and generated IFN-γ-producing progeny, whereas terminally differentiated IFN-γ-producing cells failed to induce disease. Acquisition of IFN-γ therefore marks progression towards an effector state but is not, by itself, sufficient to confer colitogenic activity ^22^. Interestingly, whereas depletion of differentiated IFN-γ-producing progeny did not alter disease progression in that study, depletion of Th17-derived CD8αβ⁺ cells in our model attenuated intestinal inflammation. This distinction suggests that the contribution of differentiated progeny to intestinal pathology depends not simply on their acquisition of inflammatory cytokine production, but also on the developmental program they have undergone. Our findings thus extend the concept of T-cell pathogenicity by revealing that stem-like Th17 cells not only possess the developmental capacity to initiate disease but also generate distinct effector progeny that contribute to its maintenance.

Our findings reveal that the developmental potential of stem-like Th17 cells thus extends beyond a conventional Th1-like phenotype. The transition was directional: stem-like cells efficiently generated CD8αβ⁺ progeny, whereas differentiated CXCR6⁺ effectors failed to regenerate the stem-like compartment. Transcriptional states resembling CD8 T cells have been described within the Th17 lineage. single-cell analysis of CNS-infiltrating fate-mapped Th17 cells in experimental autoimmune encephalomyelitis identified a cluster annotated as CD8-like from *Nkg7*, *Ccl5* and *Cd8a* expression ^29^. Those cells retained *Cd4* and were defined transcriptionally. Our CD8 T cell population described here is distinguished by several phenotypic and developmental features: it has extinguished CD4 and carries the CD8αβ heterodimer and NKG2D as surface protein across lymphoid and intestinal tissues. The same distinction separates it from cytotoxic CD4 T cells reported in Crohn’s disease and from GZMK⁺EOMES⁺ CD4 T cells identified in mouse and human colitis ^30^, with which it shares *Nkg7*, *Ccl5* and *Gzmk* expression but differs in its documented developmental origin and surface phenotype.

The identification of Zeb2 as a critical regulator of CD8-like differentiation provides a molecular link between Th17 plasticity and acquisition of a CD8-associated effector program. In conventional CD8 T cells, T-bet induces Zeb2, and these transcription factors cooperate to promote terminal effector differentiation while restricting memory-associated programs ^31,32^. Interestingly, stem-like Th17 cells have previously been shown to share transcriptional features with early-memory CD8 T cells ^24^. Consistent with this regulatory axis, Th17-derived CD8-like cells showed increased *Tbx21* and *Zeb2* expression and predominantly acquired a KLRG1⁺ effector phenotype. Importantly, disruption of *Zeb2* in stem-like Th17 cells markedly impaired CD8-like cell generation and reduced colitogenic activity, indicating that Zeb2 is functionally required for this differentiation program. This transition was accompanied by pronounced downregulation of *Thpok*, suggesting that acquisition of CD8-like identity involves not only induction of an effector program but also relaxation of the transcriptional circuitry maintaining CD4 lineage identity. Intestinal CD4⁺ T cells have previously been shown to downregulate ThPOK and acquire CD8αα in association with Runx3 induction, highlighting the intrinsic plasticity of T-cell identity in the intestinal environment ^33^. Notably, Th17-derived CD8-like cells instead acquired CD8αβ without significant induction of *Runx3*, pointing to a distinct route of lineage remodeling. Thus, stem-like Th17 cells may engage components of a transcriptional program normally associated with CD8 effector differentiation to generate the CD8-like state.

Importantly, the identification of related transcriptional states in the human intestine extends the potential relevance of our findings beyond experimental colitis. Reanalysis of independent intestinal CD4 T-cell datasets from patients with Crohn’s disease and ulcerative colitis revealed stem-like, transitional and CD8-like states, including CD8-like populations within the TEMRA compartment ^27^. These findings are consistent with recent observations that stem-like CD4 T cells enriched in inflamed intestinal tissues are clonally related to proinflammatory populations, including Th17 and cytotoxic-like states, and with evidence of extensive inflammation-associated plasticity among intestinal CD4 T cells in IBD ^28^. The recurrence of these transcriptional states across independent datasets and distinct forms of IBD suggests that key features of the developmental organization identified in mice may also operate in the human intestine. These observations support the potential relevance of this developmental organization to the chronicity of intestinal inflammation in human IBD

The developmental organization described here offers a reading of a long-standing clinical paradox. Neutralization of IL-17A or of the IL-17 receptor failed to improve Crohn’s disease and was associated with exacerbation ^10,13^, whereas blockade of IL-12/IL-23 p40 and of IL-23 p19 is effective ^34,35^. Because IL-23 drives the acquisition of pathogenic properties by Th17 cells [Ahern], one possibility is that IL-23 blockade acts upstream of the developmental program described here, restraining the generation of pathogenic effector progeny, whereas IL-17 neutralization may leave this developmental process largely unaffected while interfering with the protective functions of IL-17 in the intestinal barrier.

Another clinically relevant finding of our study is the expression of NKG2D by Th17-derived CD8αβ⁺ effector cells. NKG2D has already been explored as a therapeutic target in Crohn’s disease. Although an initial randomized, placebo-controlled trial of an anti-NKG2D antibody reported improvement in disease activity at week 12, a subsequent phase IIb study yielded inconsistent clinical outcomes ^36,37^. The identification of Th17-derived CD8αβ⁺ cells as an NKG2D-expressing population contributing to intestinal pathology provides a new biological perspective on these clinical observations. It raises the possibility that the abundance and functional activity of this population may influence the therapeutic response to NKG2D blockade. Our findings therefore provide a rationale for investigating whether targeting NKG2D-expressing pathogenic Th17 progeny could represent a therapeutic opportunity in selected patients with IBD.

Collectively, our findings identify a Zeb2-dependent developmental programme through which stem-like Th17 cells generate pathogenic CD8αβ⁺ effector progeny that contribute to chronic intestinal inflammation. The identification of related transcriptional states in human IBD supports the potential relevance of this developmental organisation to intestinal disease chronicity. Beyond expanding the concept of Th17 plasticity, our study provides a rationale for exploring therapeutic strategies that target both pathogenic effector populations and the developmental processes responsible for their generation, with the aim of achieving sustained remission in IBD.

## METHODS

### Mice

C57BL/6-*Il17a*Cre Rosa26-eYFP mice were provided by Julien Marie (CRCL, Lyon, France), and C57BL/6 TCF1-YFP reporter mice were provided by Christelle Harly (CRCI2NA, Nantes, France). C57BL/6J recombination-activating gene 1-deficient (*Rag1^−/−^*) mice were maintained in our animal facility in accordance with the general guidelines of the institute, and approval for their use in this study was obtained from the Institutional Ethic Committee for Laboratory Animals (CIEPAL-Azur)

### Murine CD4+ T-cell isolation and Th17 differentiation

CD4+ T cells were purified from mouse spleens of *Il17a*Cre Rosa26-eYFP fate-mapping mice or TCF1-YFP reporter mice using Dynabeads Untouched Mouse CD4 T cells (Invitrogen) according to the manufacturer’s instructions. CD4+ T cells were activated with 2 μg/ml anti-CD3ε and 2 μg/ml anti-CD28 antibodies and differentiated under Th17-polarizing conditions in the presence of TGF-β1 (5 ng/ml, Peprotech), IL-6 (30 ng/ml, R&D Systems), IL-1β (20 ng/ml, Peprotech), IL-23 (20 ng/ml, Peprotech) and anti-IFN-g (10 μg/ ml) for 6 days in the IMDM+Glutamax (Gibco) supplemented with 25 mM HEPES, 5% fetal bovine serum (HyClone, Cytiva), 100 IU/ml penicillin, 100 μg/ ml streptomycin and 5 μM β-mercaptoethanol (both from ThermoFisher Scientific).

### Th17 adoptive-transfer model of chronic colitis

CD4⁺CD8α⁻YFP⁺ Th17 cells were isolated by cell sorting on a BD FACSAria. Post-sort purity was assessed by reanalysis of an aliquot of the sorted fraction and was consistently above 99,8%. Sorted cells (1 × 10^6^) were injected intraperitoneally (i.p) into *Rag1*⁻/⁻ recipient mice to induce colitis. Unless otherwise indicated, mice were monitored for 5 weeks after transfer. Clinical score was graded semi-quantitatively from 0 to 4 for each of the four following criteria: hunching, weight loss, diarrhea, and colon length as described ^38^

### DSS-induced colitis

Acute intestinal inflammation was induced in immunocompetent *Il17a*Cre Rosa26-eYFP fate-mapping mice by administration of 3% dextran sulfate sodium (DSS) in their drinking water for 3 days and a final cycle of water for 3 days before sacrifice. Control mice received drinking water alone.

### Isolation of lymphoid and intestinal cells

Single-cell suspensions from spleen and mesenteric lymph nodes (MLNs) were obtained by mechanical dissociation through 70-μm cell strainers. Splenic erythrocytes were removed by red blood cell lysis.

For isolation of intestinal lamina propria cells, the small intestine (SI) and colon were collected, cleaned of surrounding adipose tissue, washed in cold PBS and cut into approximately 1-cm pieces. Tissues were enzymatically digested at 37 °C under continuous agitation using Liberase DH (Roche) and DNase I (Roche) in supplemented RPMI (Gibco). Cell suspensions were filtered sequentially through 100-μm and 40-μm strainers and centrifuged before downstream flow-cytometric analysis.

### Flow cytometry and cell sorting

Single cell suspensions were prepared from mesenteric lymph nodes (MLN), spleen (SPL), small intestine (SI), colon Lamina Propria (cLP) and Blood as previously described ^7^ and were stained with different combinations of antibodies for FACS analysis (FACScanto, BD Biosciences) as indicated in the figures

The following antibodies from BD Biosciences, Biolegend or eBiosciences were used:

Anti-mouse TCRβ, (clone H57-597), anti-CD3e (clone 145-2C11), anti-CD4 (clone RM4-5), anti-CD8α (clone 53-6.7), anti-CD8β (clone YRS156.7.7), anti-CD44 (clone IM7), anti-CD127 (clone A7R34), anti-SLAMF6 (clone 330-AJ), anti-CXCR6 (clone SA051D1), anti-NKG2D (clone CX5), anti-KLRG1 (clone 2F1/KLRG1). IL-17 lineage-traced and TCF-1 cells were identified by YFP expression. Dead cells were excluded using a fixable viability dye.

For intracellular cytokine analysis, cells were stimulated with PMA, ionomycin and Brefeldin A for 5 h, labelled with an anti-CD4 and anti-CD8 antibodies and fixed with the FoxP3-fixation/permeabilization buffer (eBioscience) as described ^7^. Cells were subsequently stained with an anti-IFN-γ, (clone XMG1.2) and anti-IL-17 (clone TC11-18H10), and anti-TNF-a (clone MP6-XT22) antibodies in Saponin.

### Adoptive transfer of stem-like and effector Th17 cells

To functionally assess the developmental potential of distinct Th17 states, TCRβ+YFP+ cells were isolated from Th17 fate-mapping colitic mice and separated according to SLAMF6 or TCF-1 YFP and CXCR6 expression or CD4 and CD8a. Sorted populations were independently transferred into secondary *Rag1^−/−^* recipients and monitored for 5 weeks for body-weight changes and clinical score of colitis. Cell sorting was performed using a BD FACSAria (BD Biosciences).

### In vivo CD8 depletion

To determine the functional contribution of CD8-like cells to chronic colitis, Th17-transfer recipient mice were treated, one week after, with depleting antibodies CD8α (100 μg/mouse/injection, Biotem Clone YTS 169.4) or CD8β (100µg/mouse/injection, BioXcell, clone 53-5.8) twice per week. Control mice received the corresponding isotype antibody (rat IgG2b isotype control, R&D Systems) twice per week by i.p injection

### Zeb2 disruption in stem-like Th17 cells

To investigate the requirement for Zeb2 in CD8-like differentiation, *Zeb2* was disrupted by CRISPR–Cas9 in purified SLAMF6+ stem-like Th17 cells. Chemically modified single-guide RNA (Alt-R sgRNA; Integrated DNA Technologies, IDT) was reconstituted in IDTE buffer and combined with Alt-R™ S.p. HiFi Cas9 Nuclease V3 to form ribonucleoprotein (RNP) complexes. RNPs were assembled using a 1:1.2 molar ratio of Cas9 to sgRNA, targeting final electroporation concentrations of 4 µM Cas9 and 4.8 µM sgRNA in the 20 µL reaction and incubated at RT for 20 min. The preassembled RNP was gently mixed with 1×10^6^ cell immediately before transfer to a 20 µL Nucleocuvette Strip. Electroporation was performed using the Lonza 4D-Nucleofector X Unit with the P3 Primary Cell 4D-Nucleofector X Kit and program DN-100, as specified by Lonza for mouse T cells in the 20 µL format. Immediately after nucleofection, 80 µL of pre-warmed, fully supplemented IMDM medium was added to each well, and cells were transferred to pre-equilibrated culture plates for recovery at 37 °C and 5% CO2. Cells were then expanded for 3 days before transfer. Guide RNA sequences for Zeb2.1(G1): GGTGAACTATGACAACGTAG, and for Zeb2.2 (G2): CAACGTAGTGGACGCAGGCT. Alt-R^TM^ Cas9negative control crRNA was used as control.

Following *Zeb2* disruption, cells were transferred into Rag1−/− recipients. Body weight and clinical colitis scores were monitored for 5 weeks. The generation of CD8-like cells was subsequently quantified by flow cytometry in lymphoid and intestinal tissues.

### Quantitative real-time PCR

CD4^+^CD8α^−^ and Th17-derived CD4^−^CD8α^+^ cells from spleen of Th17 fate-mapping colitic mice were sorted and total RNA was extracted using TRIzol reagent with subsequent isopropanol precipitation following manufacturer’s instructions. RT-qPCR was performed after reverse transcription (Superscript II, Life Technologies) using SYBR Green and the primers designed for *Cd8a, ACTACCAAGCCAGTGCTGCGAA, ATCACAGGCGAAGTCCAATCCG)*, *Zeb2,*(*GCAGTGAGCATCGAAGAGTACC, GGCAAAAGCATCTGGAGTTCCAG)*, *Runx3*(CAGGTTCAACGACCTTCGATTCG, TCCACAGTGACCTTGATGGCTC), *Tbx21*(ACCACCTGTTGTGGTCCAAGTT, CCACGGTGAAGGACAGGAAT) and *Thpok* (*Zbtb7b*) (ATGGGATTCCAATCAGGTCA, TTCTTCCTACACCCTGTGCC). Results were normalized to the 36B4 gene with the 2ΔCt method ^39^.

### Single-cell RNA sequencing and pre-processing of the data

Viable IL-17 lineage-traced cells were isolated from spleen and MLNs of Th17 fate-mapping colitic mice by fluorescence-activated cell sorting. Approximately 3 × 10^5^ cells were processed for scRNA-seq at the UCA GenomiX facility (Valbonne, France).

Cells were loaded on a Chromium Controller (10× Genomics). scRNA libraries were prepared according to the 10× Genomics protocol (Chromium™ Single Cell 3′ Reagent Kit, v3.1 Chemistry) and were sequenced on NextSeq 500/550 High Output flow cell from Illumina. CellRanger (version 3.0.2) was used to generate fastq files and align to the mouse genome reference sequence GRCm39. Filtered feature-barcode matrices were then uploaded with the Read10X function from the package Seurat (version 4.3) ^40^ into R software (version 4.6.1). Low-quality cells were removed using filters for percentage of mitochondrial content > 6.5%, gene number > 1,259 and number of UMI > 2,5112. Gene expression was normalized via the SCTransform function with method = “glmGamPoi” ^41,42^ by 10,000 variable features, and samples were integrated after setting 10,000 integration features.

### Cell clustering analysis and visualization

RunPCA and RunUMAP with dims=1:20 on integrated data were used for dimensionality reduction and FindClusters with resolution 0.2 for clustering. Identified cell clusters were plotted with uniform manifold approximation and projection (UMAP).

### Transcriptional entropy and pseudotime analysis

The developmental organization of Th17-derived populations was assessed using diffusion pseudotime (DPT) from CellRank2 and Palantir v. 1.3.6. Cluster 0 was designated as the early/root population based on its stem-like transcriptional state. Pseudotime distributions were compared across transcriptional clusters.

Cell-state entropy was calculated using Palantir to estimate differentiation potential, with higher values indicating greater developmental plasticity.

### Bulk RNA sequencing

Th17-derived CD8-like cells and conventional CD8 T cells were sorted, and total RNA And sequencing were performed by BGI company (Hong Kong).

Reads received from the BGI were aligned using STAR against MM10 reference genome on Azzurra cluster (please, include acknowledgments https://calculs.univ-cotedazur.fr/?page_id=518&lang=en). For each sample counts further were calculated via htseq-count. Differential expression analysis was performed in R studio v.4.6.1 using DeSEQ2 v.1.38.3 library on 12,000 most expressed genes with the model design = ∼ condition.

### Reanalysis of human intestinal CD4+ T cell single-cell datasets

Publicly available single-cell transcriptomic datasets of intestinal CD4⁺ T cells from patients with Crohn’s disease (CD) ^27^ and ulcerative colitis (UC) ^28^ were independently reanalyzed to investigate the presence of transcriptional programs related to the murine Th17-derived CD8-like population.

#### Crohn’s disease datasets

Human intestinal T-cell multiomic data^27^ from patients with CD and non-IBD controls were analyzed using Seurat in R. RNA and surface protein expression data were integrated using weighted nearest-neighbor (WNN) analysis, and cell populations were visualized using Harmony-based UMAP embeddings. To identify human T-cell populations transcriptionally related to murine Th17-derived CD8-like cells, a gene signature derived from our mouse scRNA-seq analysis was converted to human orthologues and scored using UCell. WNN clusters 16 and 21, exhibiting the strongest enrichment for this signature within the TEMRA compartment, were highlighted and examined separately. The frequency of CD8-like-related cells among intestinal TEMRA cells was compared between patients with CD and controls at the individual-donor level. An independent intestinal CD4⁺CD103⁺ T-cell dataset was additionally reanalyzed using Seurat. Cells were grouped into ten transcriptionally defined clusters (C0–C9), independently of the WNN classification described above. Expression of selected genes associated with stem-like, Th17, regulatory, transitional and CD8-like/cytotoxic programs was visualized using ComplexHeatmap. Gene expression was scaled by gene and displayed as Z-scores.

#### Ulcerative colitis dataset

A previously published scRNA-seq dataset of intestinal CD4⁺ T cells from patients with UC^28^ was reanalyzed, retaining the six transcriptionally annotated populations: Stem-like, TINT, Th17, ITGA1, TCM and TREG. A CD8-like transcriptional signature comprising *CD8A, NKG7, CCL5* and *GZMA* was evaluated across these populations. Signature distribution was visualized on UMAP embeddings and compared between transcriptional subsets. Expression of genes associated with cytotoxic, Th17, stem-like and regulatory programs was examined using scaled gene-expression heatmaps.

To investigate transcriptional relationships among the identified populations, trajectory inference was performed using Slingshot, based on principal component analysis (PCA). Pseudotime values were compared across the annotated populations and projected onto the UMAP embedding together with the inferred trajectory. CD8-like signature scores were subsequently mapped onto the same embedding to assess their distribution along pseudotime. These analyses were interpreted as inferred transcriptional relationships rather than direct evidence of cellular lineage differentiation.

### Statistical analysis

For computational analyses, all statistical analysis and figures were generated using R software. A p-value <0.05 was considered statistically significant. All data were analyzed using GraphPad Prism software using an appropriate two-tailed Student’s t-test with Bonferroni adjustment when comparing two groups. When more than two groups were compared two-way analysis of variance (ANOVA) was used. Statistical significance was considered at p<0.05. Experimental values are presented as mean ± standard deviation (SD) of at least three biological replicates. **For single-cell datasets**, statistical analyses were performed using R (version 4.6.1). Differences in the proportions of CD8-like-related cells among intestinal TEMRA cells between patients with Crohn’s disease and controls were assessed using a two-sided Wilcoxon rank-sum test (Mann–Whitney U test). Individual donors were considered independent biological replicates. Exact *P* values were calculated where applicable, and statistical significance was defined as *P* < 0.05.

## Acknowledgments

We would like to thank M Arase and K Takeda for sharing the multi-omics datasets with us. The work was supported by the Agence Nationale de la Recherche (ANR-24-CE14-4619; ANR-19-CE14-0021-01). We would like to acknowledge the UCA Genomic Facility (Valbonne, France) and the PEMED animal core facility (Nice, France)

## Author Contributions

A.W and C.B-W conceived the project designed the experiments and wrote the manuscript. B.G, L.A, and M.F performed experiments and analyzed data. RV analyzed the RNAseq data. G.A, I.S, A.H, H.C, T.V, M.J-C, L. PB and D.M actively contributed to the discussion of results and provided helpful advice throughout the study.

---

**Figure S1:**
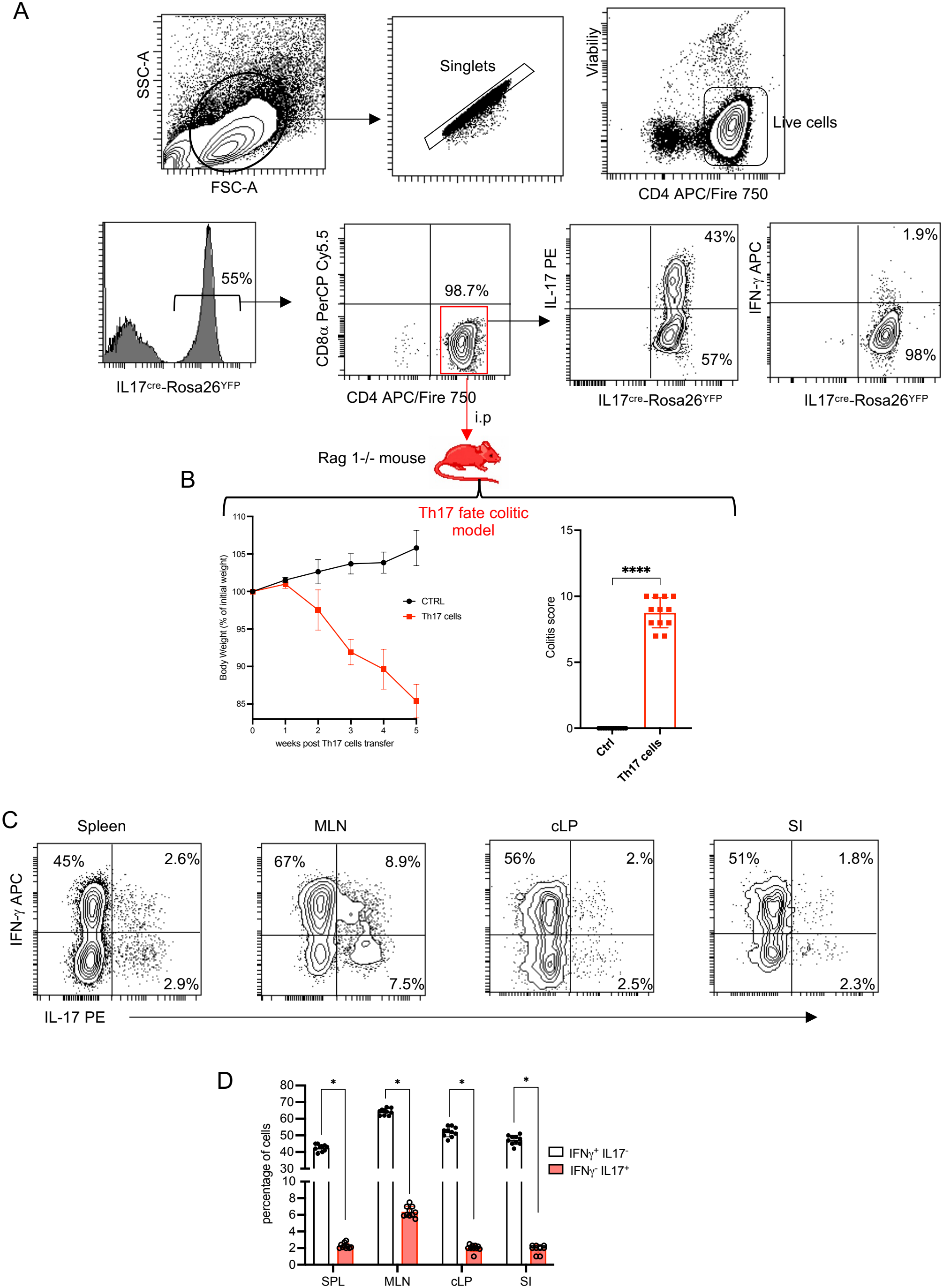
Fate-mapped Th17 cells induce colitis and acquire IFN-γ. **(A**) Representative flow cytometry gating strategy for the isolation of IL-17 fate-mapped Th17 cells. Naive CD4+CD62L+CD25- cells from spleen of IL-17^Cre^ Rosa26^YFP^ mice cultured for 6 days under Th17 conditions. Live singlet YFP⁺ cells were gated within the CD4⁺CD8⁻ T cell compartment and analyzed for IL-17 expression before adoptive transfer into Rag1−/− recipient mice. (**B**) Body-weight changes following adoptive transfer of Th17 cells into Rag1−/− recipients (left) and colitis score at 5 weeks after transfer (right) (n=12). Control mice are shown in black and Th17-transferred mice in red. (**C**) Representative flow cytometry analysis of IL-17 and IFN-γ by transferred cells 5 weeks after transfer in different tissues as indicated. (**D**) Quantification of IFNγ⁺IL-17⁻ and IFNγ⁺IL-17⁺ cells across the indicated tissues. *p<0.05; ****p<0.0001

**Figure S2.**
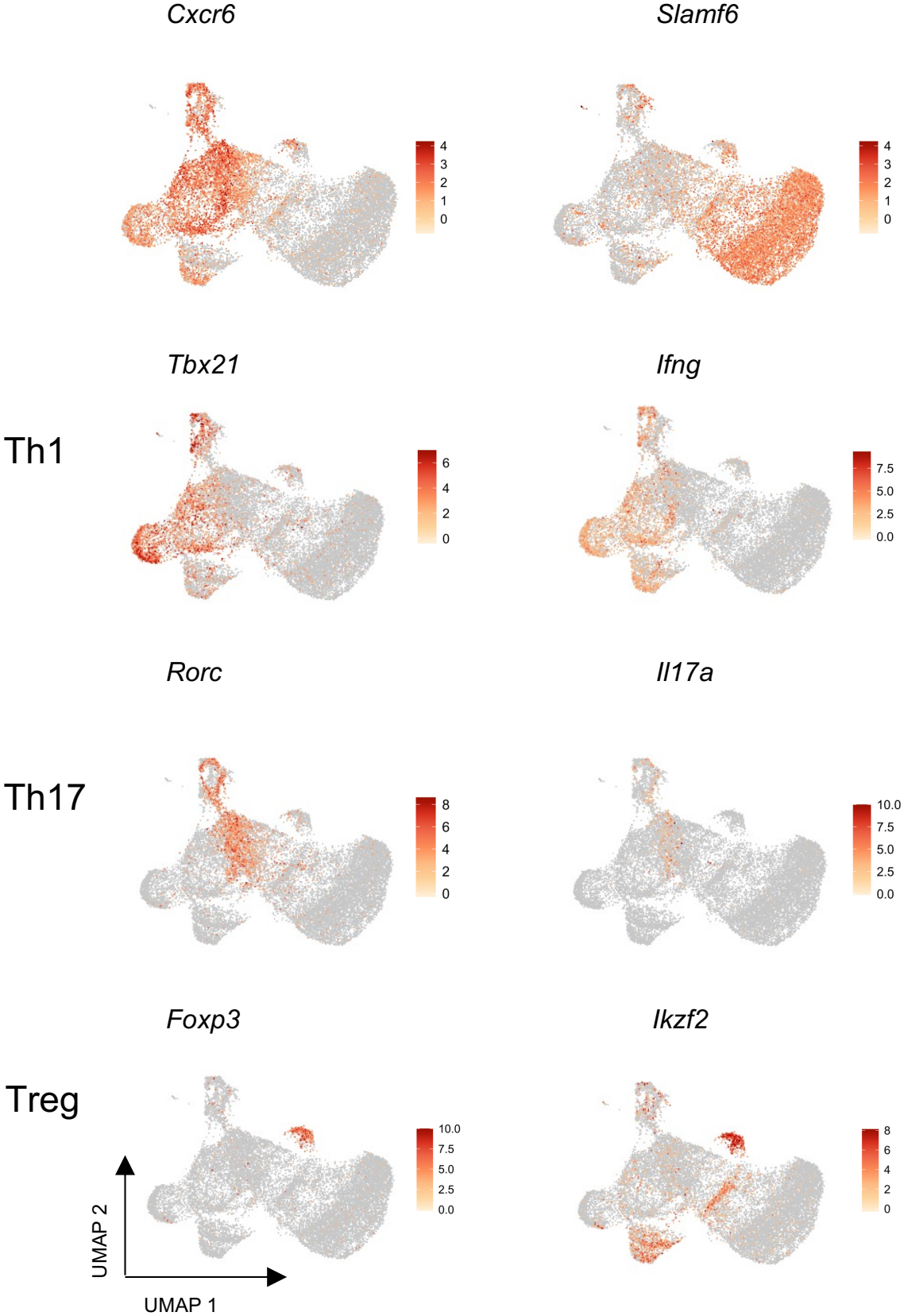
Th17 fate mapping reveals extensive plasticity during chronic colitis. UMAP feature plots showing the distribution of genes associated with stem-like (*Slamf6*), effector (*Cxcr6*), Th1 (*Tbx21, Ifng*), Th17 (*Rorc, Il17a*) and regulatory T cell (*Foxp3, Ikzf2*) programs across Th17-derived cells. Color intensity indicates normalized gene expression.

**Figure S3:**
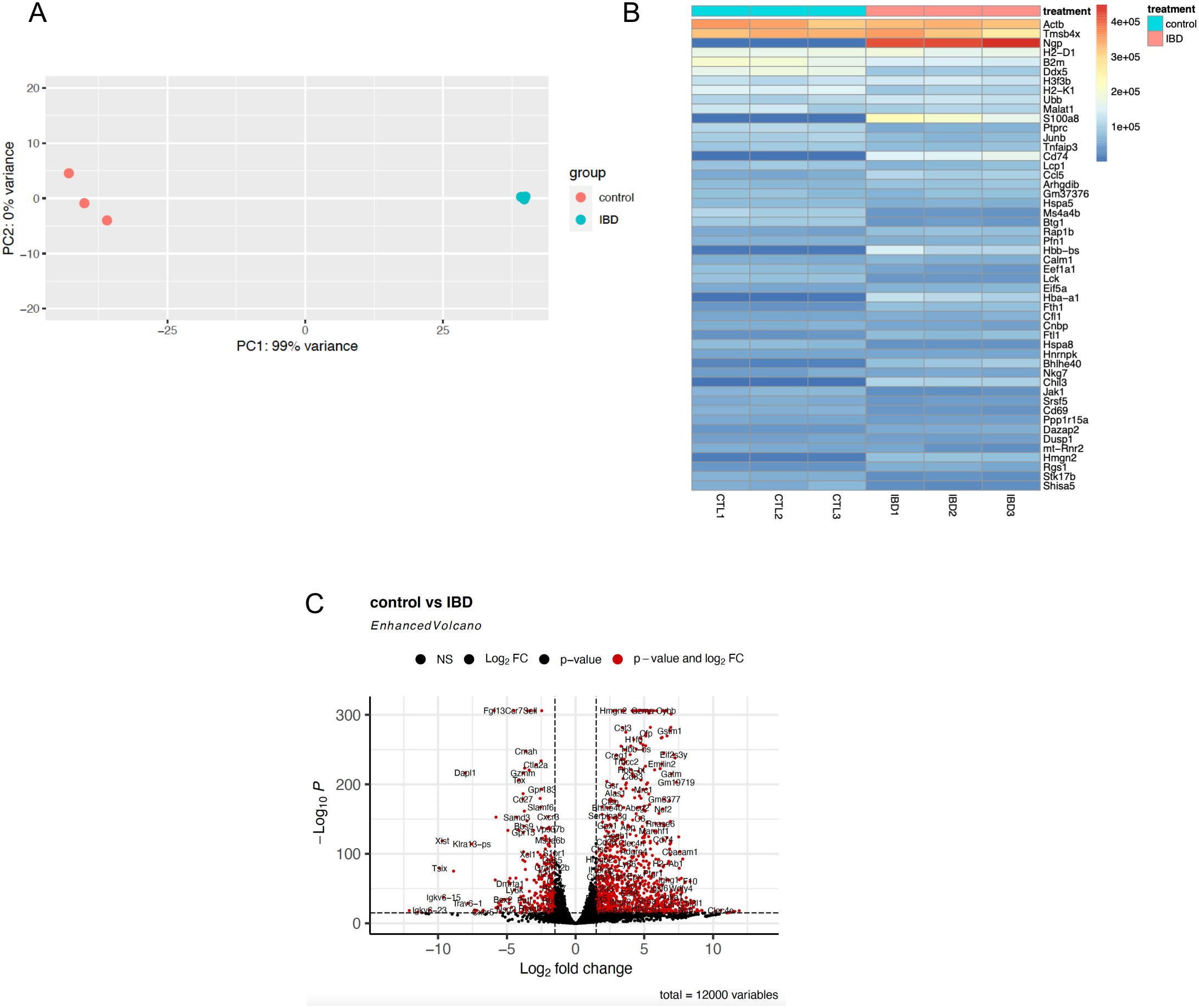
Th17-derived CD8-like cells display a transcriptional program distinct from conventional CD8 T cells. (**A**) Principal component analysis (PCA) of bulk RNA-seq profiles from conventional CD8 T cells (control) and Th17-derived CD8-like cells isolated from Th17 fate-mapping colitic mice, showing separation of the two populations along PC1. (**B**) Heatmap showing the expression of selected differentially expressed genes. (**C**) Volcano plot showing differential gene expression. (**D**) Gene Ontology (GO) enrichment analysis of biological processes associated with genes upregulated or downregulated in Th17-derived CD8-like cells relative to conventional CD8 T cells. (**E)** Functional enrichment analysis of genes differentially highlighting immune- and inflammatory-related biological processes. Dot size indicates the number of genes associated with each biological process, and color indicates the −log10-transformed false discovery rate (FDR).

**Figure S4:**
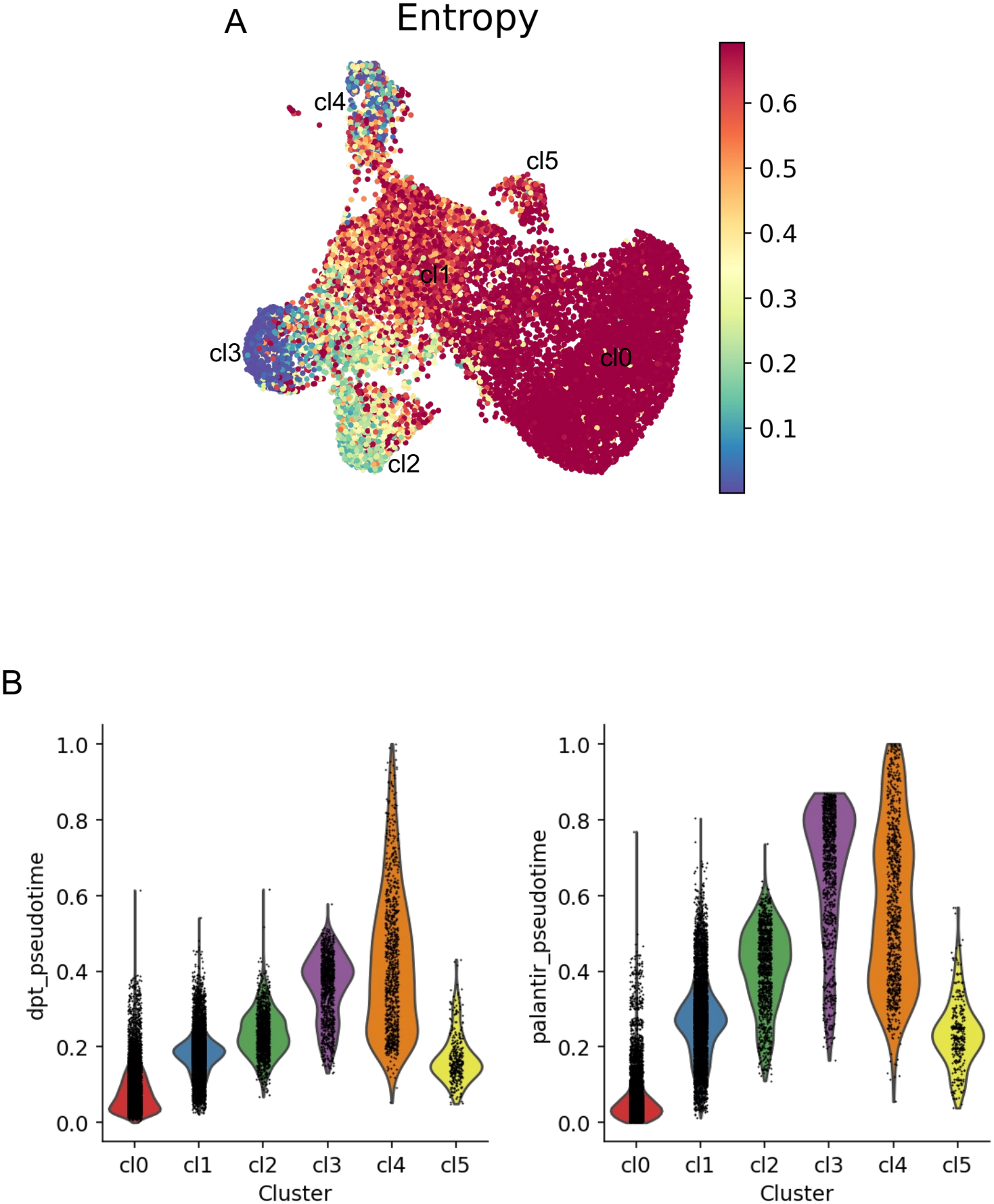
Pseudotime and transcriptional entropy analyses support a developmental hierarchy of Th17-derived cell states. **(A)** Transcriptional entropy projected onto the UMAP of Th17-derived cells. Colors indicate entropy scores, reflecting the predicted developmental potential of individual cells. Cluster 0 (cl0, stem-like) displays the highest entropy, consistent with increased developmental plasticity. (**B**) Distribution of diffusion pseudotime (DPT; left) and Palantir pseudotime (right) across the six Th17-derived clusters. Both trajectory-inference approaches consistently position the stem-like cluster (cl0) at the earliest pseudotime, supporting its location at the origin of the inferred differentiation landscape.

**Figure S5:**
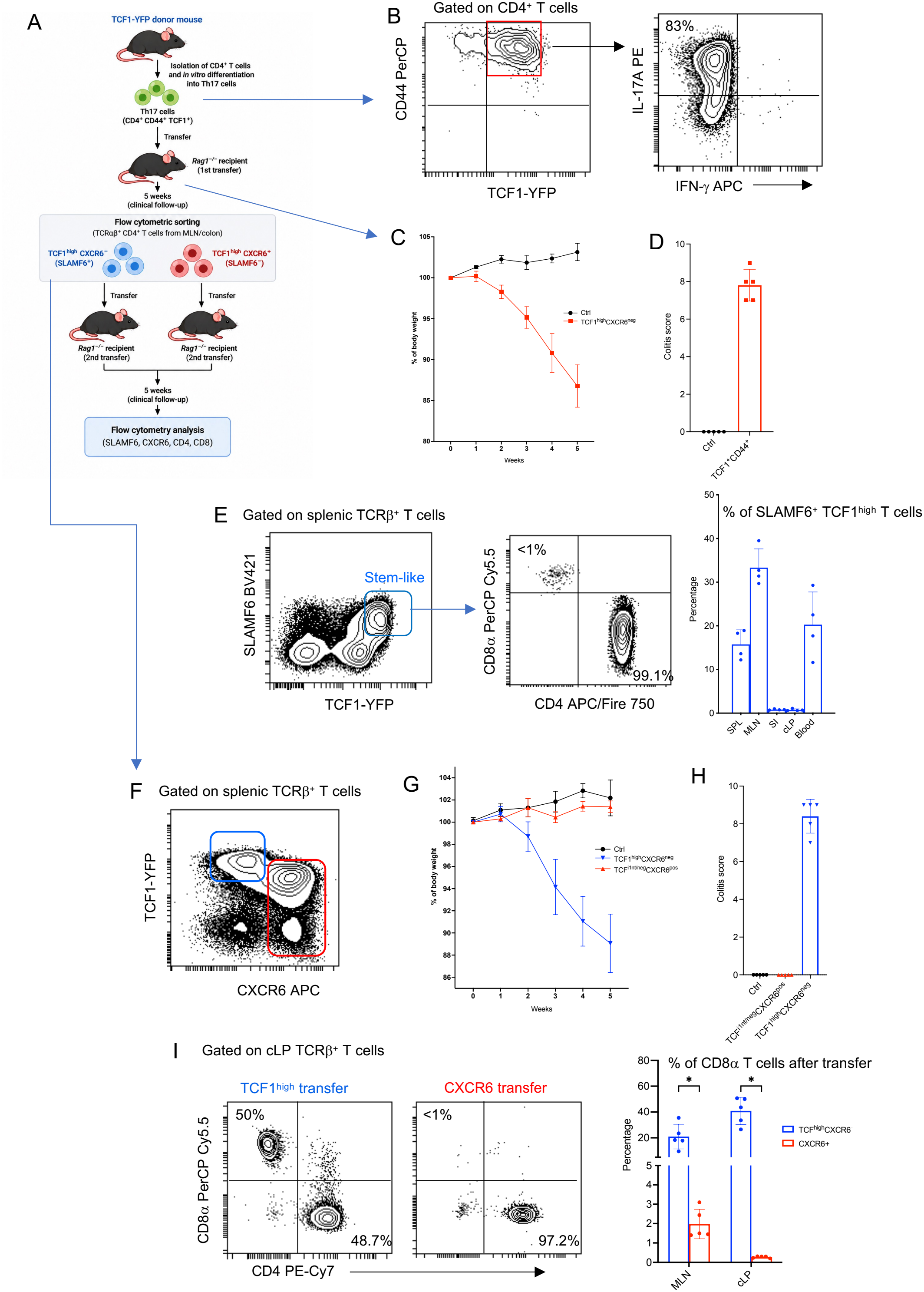
TCF1-high stem-like Th17 cells retain colitogenic potential and generate CD8-like effector cells. **(A**) Schematic representation of the sequential adoptive transfer strategy. (**B**) Experimental strategy for the generation of TCF1-YFP Th17 cells and primary adoptive transfer. Representative flow cytometry plots show TCF1-YFP expression and IL-17A production before transfer. CD44+ TCF-1+ cells were transferred into Rag1⁻/⁻ recipients. Body-weight changes (**B**) and colitis scores (**C**) following primary transfer into Rag1⁻/⁻ recipients. **(D**) Representative flow cytometry analysis of TCF1-YFP and SLAMF6 expression among splenic donor-derived TCRβ⁺ T cells 5 weeks after primary transfer (left), CD4 and CD8α expression within the TCF1-YFP^high^ SLAMF6⁺ population (middle), and frequencies of TCF1-YFP^high^ SLAMF6⁺ cells in the indicated tissues (right). **(E**) Representative flow cytometry plot showing the populations sorted for secondary adoptive-transfer experiments: TCF1-YFP^high^ stem-like cells and TCF1-YFP⁻CXCR6⁺ effector cells. Body-weight changes (**F**) and colitis scores (**G**) following secondary transfer of TCF1-YFP^high^ stem-like or TCF1-YFP⁻CXCR6⁺ effector cells into Rag1⁻/⁻ recipients. **H**, Representative flow cytometry plots of CD4 and CD8α expression among TCRβ⁺ cells recovered from the cLP following secondary transfer (left), and quantification of CD4⁻CD8α⁺ CD8-like in the MLN and cLP (right). Each symbol represents an individual mouse(n=5). *p<0.05.

**Figure S6:**
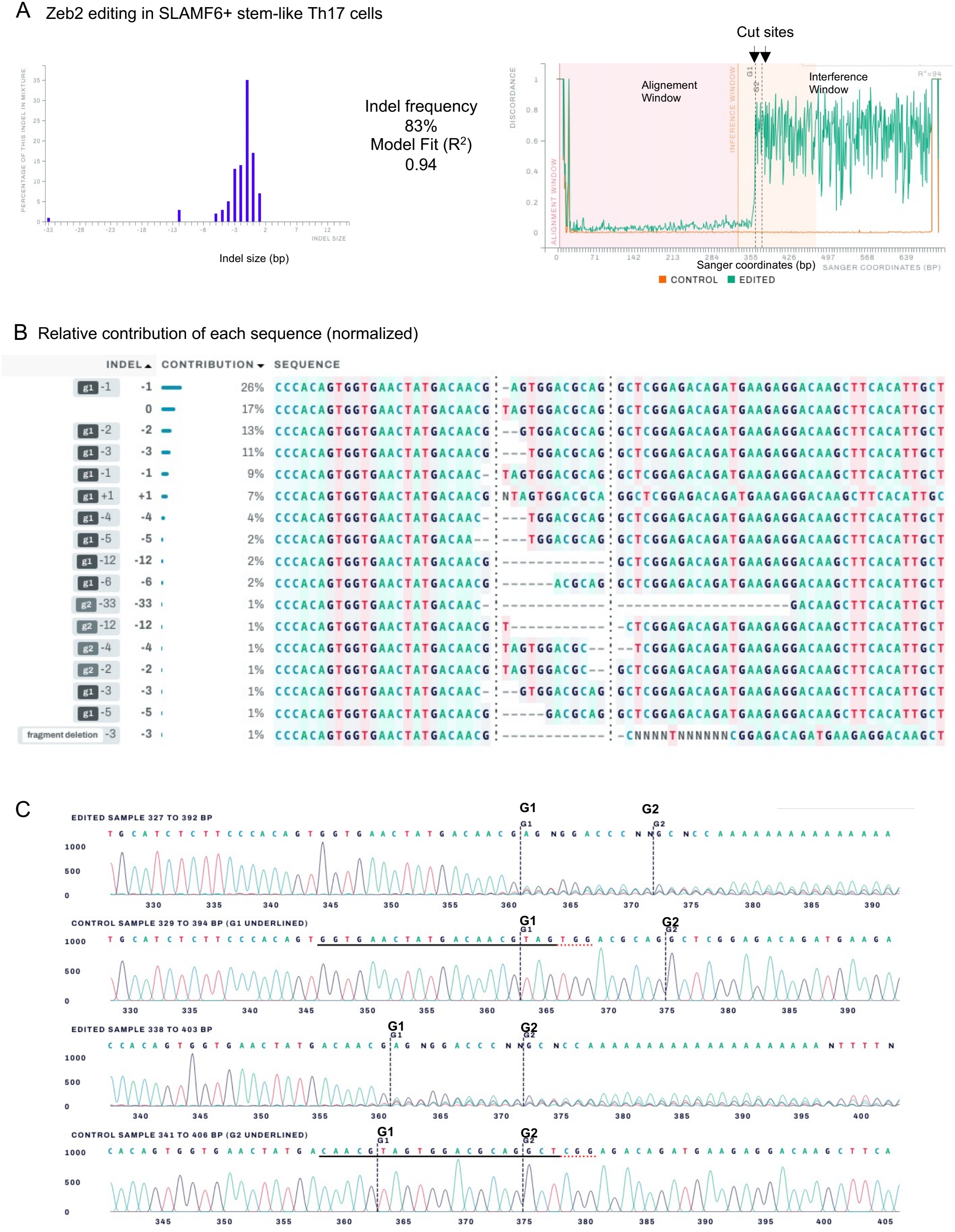
Validation of CRISPR–Cas9-mediated Zeb2 editing in SLAMF6⁺ stem-like Th17 cells. **(A)** Inference of CRISPR Edits (ICE) analysis of Sanger sequencing data from SLAMF6⁺ stem-like Th17 cells targeted with two sgRNAs against *Zeb2*. The left panel shows the distribution of insertions and deletions (indels), with an estimated editing efficiency of 83% and a model fit (R²) of 0.94. The right panel shows sequence discordance between control and edited samples across the targeted region. **(B)** Relative contributions of individual sequence variants inferred by ICE analysis, showing the distribution and diversity of indels generated at the *Zeb2* locus. **(C)** Representative Sanger sequencing chromatograms from control and *Zeb2*-edited SLAMF6⁺ stem-like Th17 cells, illustrating sequence disruption downstream of the CRISPR–Cas9 target sites (G1 and G2).

**Figure S6.**
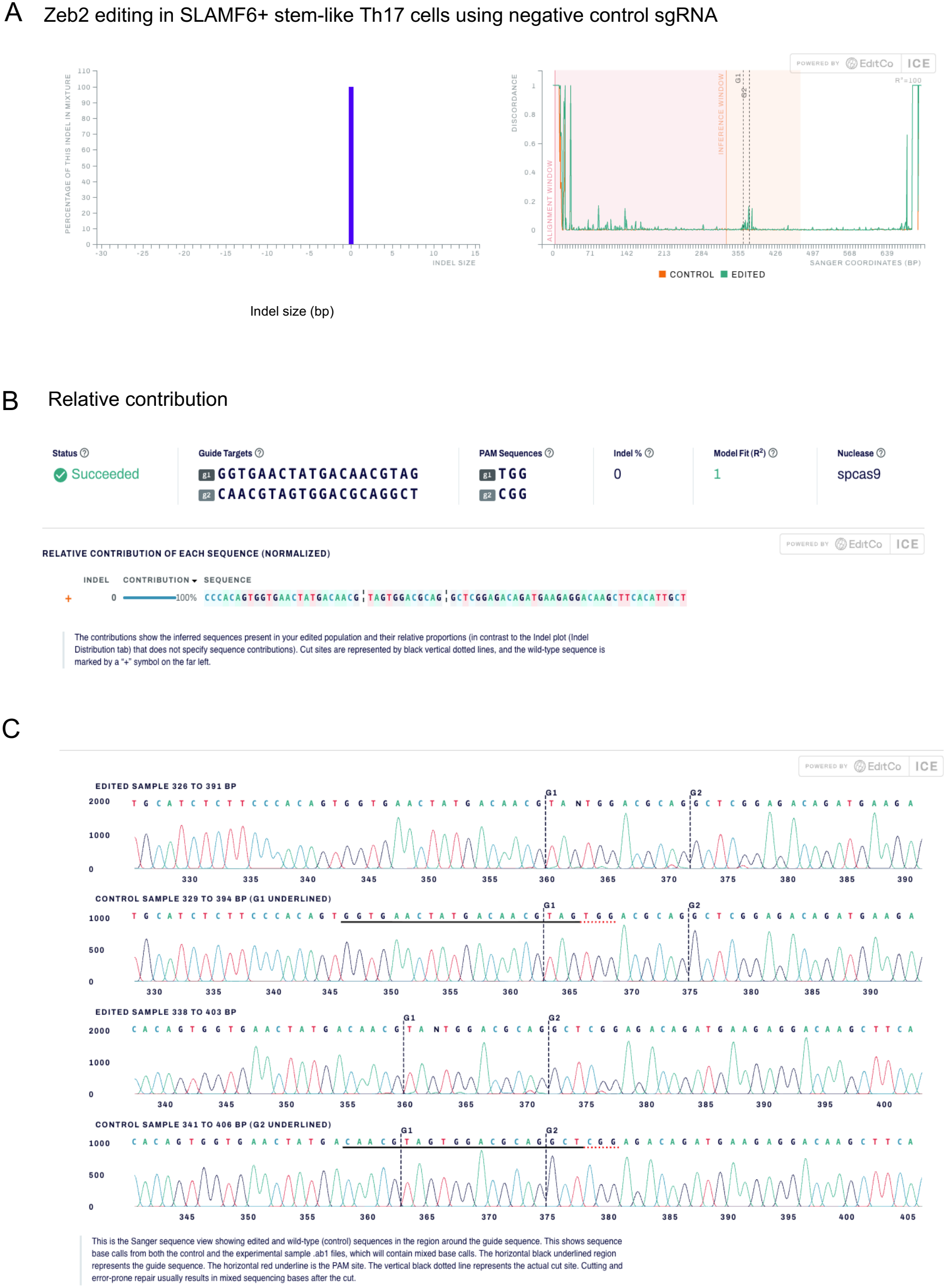
bis: Validation of the negative control sgRNA CRISPR–Cas9- in SLAMF6⁺ stem-like Th17 cells. A) ICE analysis of the *Zeb2* locus in SLAMF6⁺ stem-like Th17 cells electroporated with Cas9 and a negative control sgRNA. Indel size distribution (left) and Sanger sequencing trace discordance (right). (B) Relative contribution of inferred sequences at the *Zeb2* locus, showing 100% unmodified sequence, with no detectable indels (0% indels; R² = 1.0). (C) Sanger sequencing chromatograms of control and electroporated cells spanning the two *Zeb2* target sites (G1 and G2), showing no detectable sequence alterations at the targeted regions.

**Figure S7:**
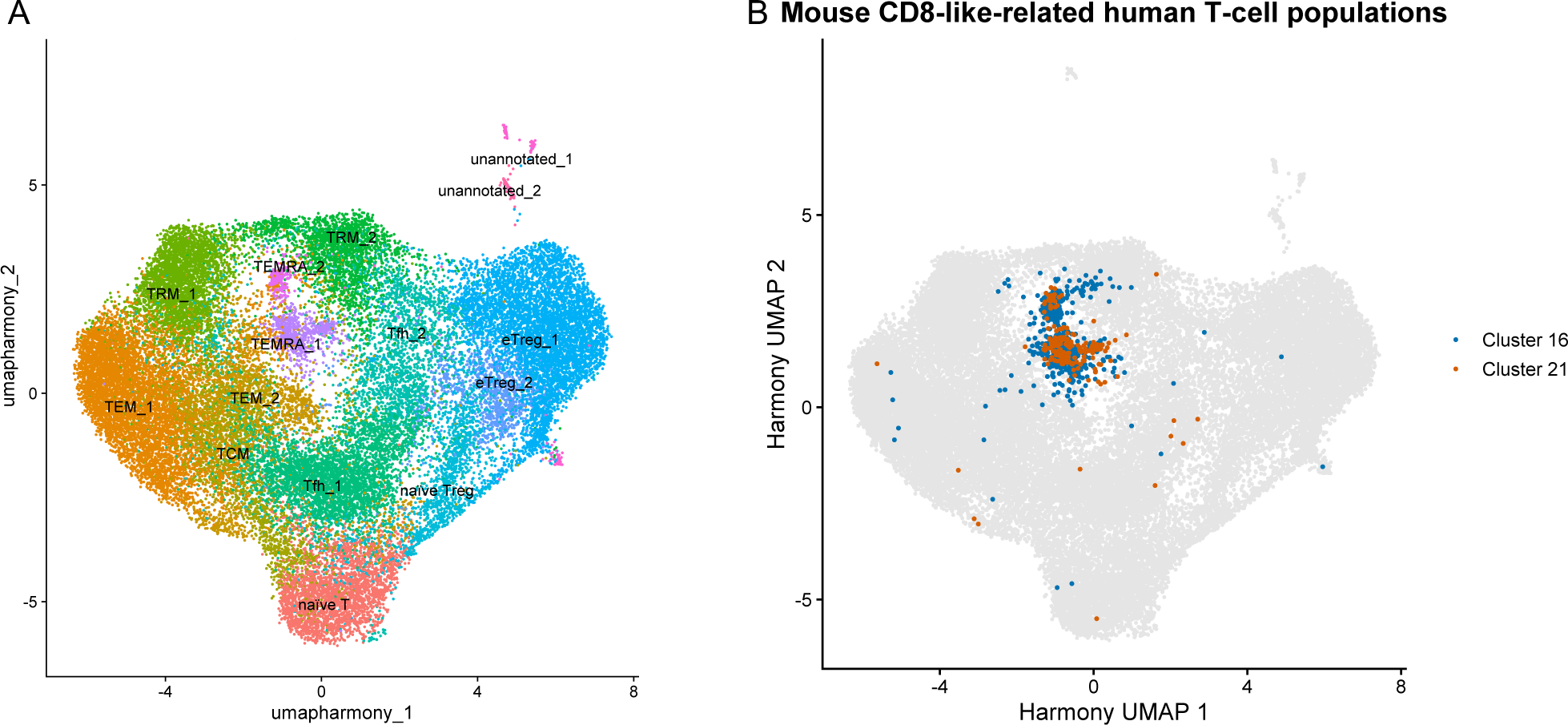
CD8-like transcriptional features across independent human intestinal CD4⁺ T-cell datasets. **(A**) Harmony-UMAP representation of human intestinal CD4⁺ T cells showing the distribution of transcriptionally defined T-cell populations. **(B**) Harmony-UMAP highlighting cells assigned to WNN clusters 16 and 21, which showed the strongest enrichment for the murine Th17-derived CD8-like transcriptional signature within the TEMRA compartment. Each dot represents an individual donor.

